# Divergent SYCP2/3 homologs promote kinetochore loading of KKT3 in *Trypanosoma brucei*

**DOI:** 10.64898/2026.12.22.776010

**Authors:** Midori Ishii, Patryk Ludzia, William Allen, Gabriele Marcianò, Samuel J. P. Taylor, Bungo Akiyoshi

## Abstract

Accurate chromosome segregation depends on the kinetochore, a protein complex that assembles on centromeres and connects chromosomes to spindle microtubules. Unlike most eukaryotes, kinetoplastids such as *Trypanosoma brucei* have a unique set of kinetochore proteins. Here we characterize the KKT16 complex, which consists of KKT16, KKT17, and KKT18, proteins distantly related to the synaptonemal complex proteins SYCP2 and SYCP3. Our biochemical assays show that the coiled-coil region of KKT18 interacts with those of KKT16 and KKT17. The crystal structure of the KKT17 N-terminal domain confirms its structural similarity to SYCP2. Using RNAi-mediated knockdown and an auxin-inducible degron system, we show that the KKT16 complex is critical for localizing the constitutive kinetochore protein KKT3, even though the complex itself is not constitutively present at kinetochores. Pulse-chase experiments show that KKT3 already bound at kinetochores is stable, whereas loading of newly synthesized KKT3 requires the KKT16 complex. SYCP2/3 homologs therefore promote recruitment, rather than retention, of a foundational kinetochore protein in mitotic *T. brucei* cells.

## Introduction

The kinetochore is a macromolecular protein complex required for accurate chromosome segregation in eukaryotes. It assembles at a specific chromosomal region called the centromere and binds spindle microtubules to drive chromosome movement (Cheeseman, 2014; Santaguida and Musacchio, 2009). Two radically different types of kinetochores are currently known. One type, found in most eukaryotes, is built from canonical kinetochore proteins such as the histone H3 variant CENP-A and the microtubule-binding protein Ndc80 (van Hooff et al., 2017). The other type is found only in kinetoplastids, a group of evolutionarily divergent flagellated eukaryotes, including *Trypanosoma brucei*, the causative agent of African trypanosomiasis. The kinetochore in *T. brucei* is composed of KKT1–25 and KKIP1–12 (Akiyoshi and Gull, 2014; Brusini et al., 2021; D’Archivio and Wickstead, 2017; Nerusheva et al., 2019; Nerusheva and Akiyoshi, 2016). Strikingly, none of these kinetochore proteins appears orthologous to any structural kinetochore protein of other eukaryotes, suggesting that kinetoplastids evolved a unique chromosome segregation machinery. Our previous study showed that KKT16, KKT17, and KKT18 form a complex and that these proteins are highly divergent homologs of SYCP2/3 (Tromer et al., 2021), axial element components of the synaptonemal complex (the structure that holds homologous chromosomes together during meiotic prophase I) (Adams and Davies, 2023). This finding led to the proposal that an ancestor of kinetoplastid repurposed parts of the meiotic machinery to assemble a unique kinetochore (Tromer et al., 2021). However, the function of KKT16–18 at *T. brucei* kinetochores remains unknown.

Centromeres in *T. brucei* do not share a DNA sequence that is common to all 11 chromosomes (Müller et al., 2018; Obado et al., 2007; Rabuffo et al., 2024), implying a sequence-independent mechanism of kinetochore specification. How *T. brucei* specifies kinetochore position remains unclear. In most eukaryotes, kinetochore position is specified epigenetically by CENP-A (Rowley and Jansen, 2025). In humans, CENP-A and the constitutive centromere-associated network (CCAN) provide an assembly platform for outer kinetochore proteins that are recruited during mitosis (Cheeseman and Desai, 2008). In *T. brucei*, six kinetochore proteins (KKT2, KKT3, KKT4, KKT20, KKT22, and KKT23) localize at centromeres throughout the cell cycle (Akiyoshi and Gull, 2014; Nerusheva et al., 2019; Nerusheva and Akiyoshi, 2016), suggesting that they may serve as an analogous platform. Among these, the two homologous proteins KKT2 and KKT3 are the most upstream in the kinetochore localization hierarchy and are therefore thought to form the base of the kinetochore (Llauró et al., 2018; Marcianò et al., 2021). Consistent with this idea, the centromere localization domain of KKT2 recognizes the N-terminus of histone H3 (Ciszek et al., 2026). However, it is unknown whether other proteins are required for the centromere localization of KKT2 or KKT3.

In this work, we characterize the *T. brucei* KKT16 complex in vitro and in vivo. Our biochemical analysis identifies interacting surfaces and reveals that the coiled-coil region of KKT18 interacts with those of KKT16 and KKT17. We also report a crystal structure of the KKT17 N-terminal domain, showing its structural similarity to SYCP2. Depletion of the KKT16 complex reduces KKT3 levels at kinetochores, even though the complex is not constitutively localized at kinetochores. Pulse-chase labeling further shows that the complex is required for loading newly synthesized KKT3 rather than for retaining the bound pool. Our findings reveal that these SYCP2/3-related proteins promote recruitment of a foundational kinetochore protein in trypanosomes, supporting the proposal that meiotic machinery was repurposed for kinetochore assembly in kinetoplastids.

## Results

### KKT16 complex associates through coiled-coil regions

We previously showed that KKT16–18 are distantly related to SYCP2/3 (Tromer et al., 2021). KKT16, like SYCP3, consists mainly of a coiled-coil domain, whereas KKT17 and KKT18, like SYCP2, have N-terminal armadillo repeat (ARM) and pleckstrin homology (PH) domains followed by a C-terminal coiled-coil domain (Figure 1A). When expressed together in *E. coli*, these proteins form a complex (Tromer et al., 2021). To determine its stoichiometry, we employed mass photometry and found that the major species had a mass consistent with a 1:1:1 KKT16-KKT17-KKT18 complex (Figure 1B, Figure S1). Using AlphaFold3 (Abramson et al., 2024), we predicted the structure of the *T. brucei* KKT16 complex at this stoichiometry. The model shows that the coiled coils of KKT16 and KKT17 interact in a parallel manner while the KKT18 coiled coil interacts with them in an antiparallel manner (Figure 1C, 1D). We next tested this model by co-expressing and purifying various combinations of full-length proteins and/or coiled-coil domains. Our attempts to purify individual full-length proteins fused with an N-terminal 6His tag from *E. coli* were successful only for KKT16 (Figure S2A, S2B). We therefore co-expressed 6His-KKT16 with untagged KKT17 or KKT18 and found that KKT17 co-purified with 6His-KKT16 (Figure S2C), showing that KKT16 can interact with KKT17 in the absence of KKT18. We also separately purified the coiled-coil domains of KKT17 (residues 451–618) and KKT18 (residues 431–598), called KKT17^CC^ and KKT18^CC^ herein (Figure S3). When mixed with the KKT16-KKT17 complex and analyzed by size-exclusion chromatography, KKT18^CC^ co-migrated (Figure 2A), confirming that these three proteins can form a complex via the coiled coil of KKT18. We next performed crosslinking mass spectrometry (XL-MS) on this KKT16-KKT17-KKT18^CC^ complex, which supported the AlphaFold3 prediction that the coiled-coil region of KKT18 is antiparallel with those of KKT16 and KKT17 (Figure 2B, 2C). We also found that KKT18^CC^ formed a complex with KKT16, but not with KKT17^CC^ (Figure S3). These results show that KKT16 can, at least in vitro, interact with KKT17 or KKT18 separately. In contrast, we found no evidence that KKT17 and KKT18 can interact without KKT16 under the conditions we tested.

**Figure 1.**
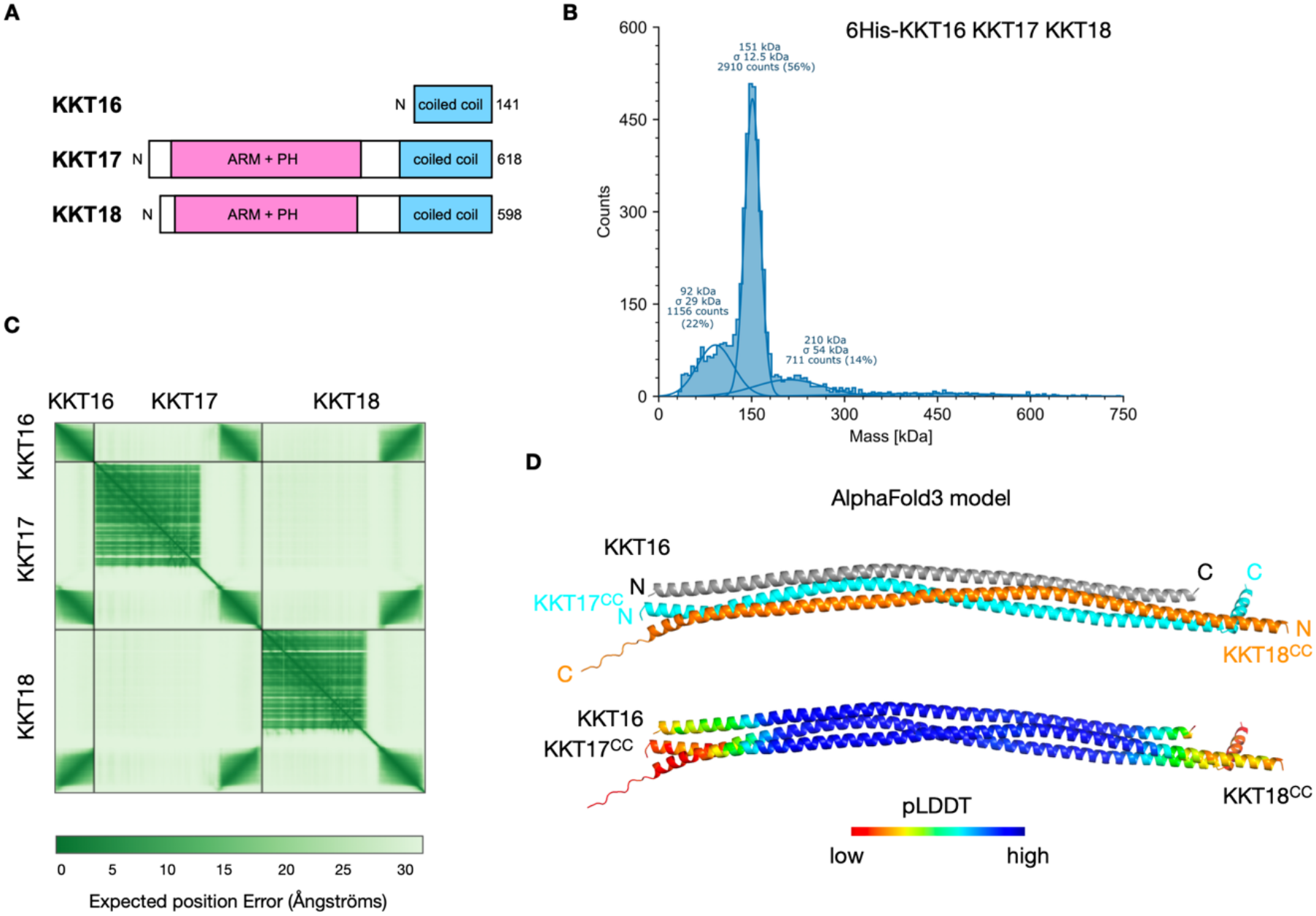
KKT16, KKT17, and KKT18 form a 1:1:1 heterotrimeric complex. (A) Domain architecture of the KKT16 complex. Schematic showing the domains of each subunit. ARM, armadillo repeat; PH, pleckstrin homology. (B) Mass photometry analysis of 6His-KKT16-KKT17-KKT18. Mass distribution of particles in a 37 nM sample. Particle populations were identified by Gaussian fitting. The calculated molecular weight, standard deviation, and number of counts for each population are shown beside each peak. The 151 kDa population corresponds to the KKT16 complex with 1:1:1 stoichiometry (KKT16:KKT17:KKT18; theoretical mass, 151.9 kDa). (C) AlphaFold3 predicts an interaction among KKT16, KKT17, and KKT18 through their C-terminal coiled coils. Full-length proteins were used for the prediction. (D) AlphaFold3-predicted structure of the KKT16-KKT17^CC^-KKT18^CC^ heterotrimeric complex. Full-length KKT16, KKT17 (residues 451–618), and KKT18 (residues 431–598) were used for the prediction. CC, coiled coil.

**Figure 2.**
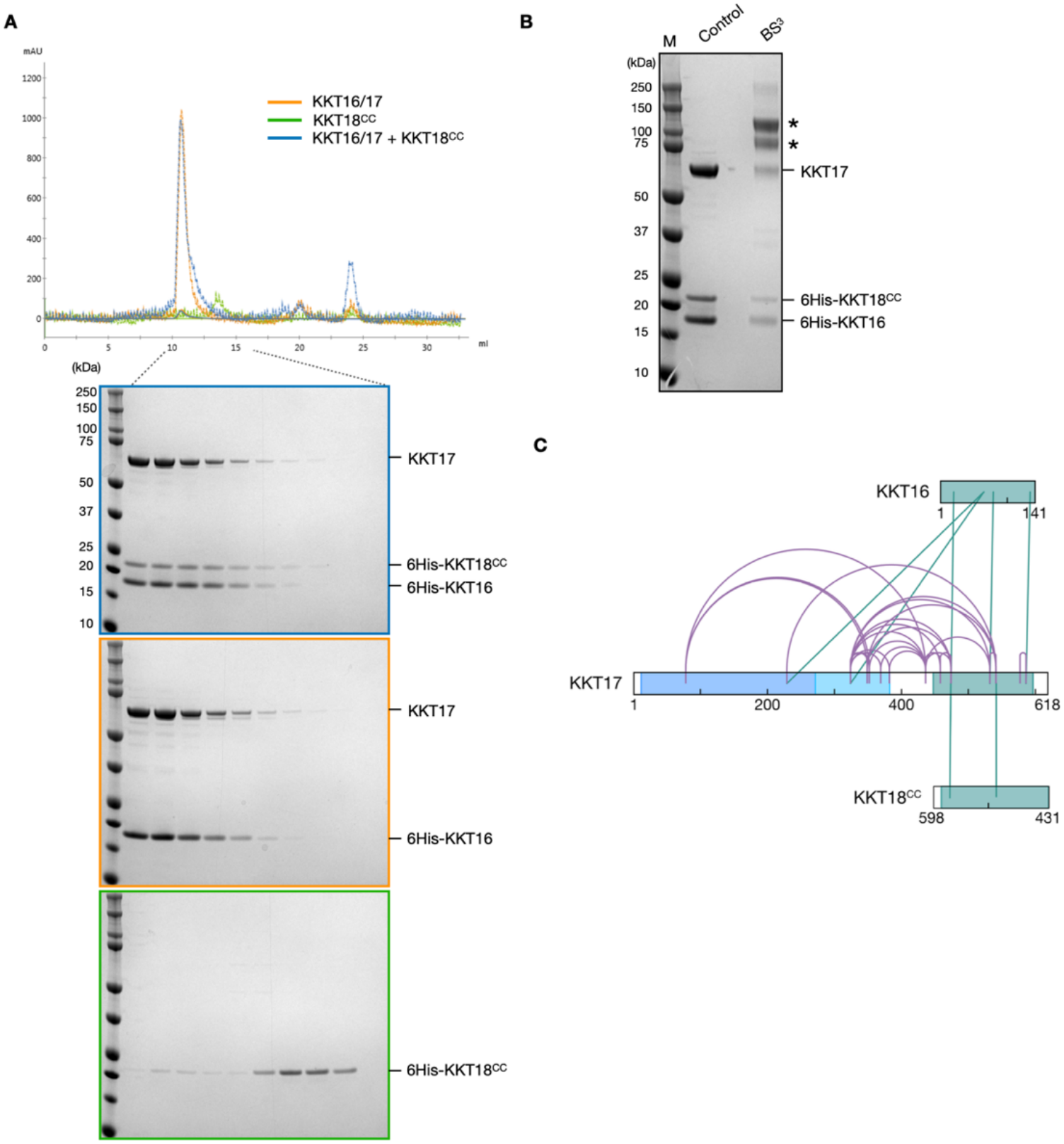
KKT18 associates with KKT16 and KKT17 through antiparallel coiled-coil interactions. (A) Size-exclusion chromatography (SEC) of KKT16/KKT17, KKT18^CC^, and KKT16/KKT17 + KKT18^CC^, measured at 215 nm (dotted line) and 280 nm (line), with SDS-PAGE analysis of the corresponding fractions. Note that KKT18^CC^ does not have any aromatic residues and therefore does not absorb at 280 nm. Peak fractions from the KKT16/KKT17 + KKT18^CC^ sample were pooled and used for XL-MS. (B) SDS-PAGE of the crosslinked proteins. Bands highlighted with an asterisk (*) were digested with trypsin and analyzed by mass spectrometry. (C) XL-MS analysis of KKT16, KKT17, and KKT18^CC^ using the BS^3^ crosslinker. pLink2 (Chen et al., 2019) was used to identify crosslinks, and xiNET (Combe et al., 2015) was used for data visualization. Green lines indicate pairs of crosslinked residues for inter-molecule crosslinks. Purple lines indicate pairs of crosslinked residues for intra-molecule crosslinks. Only crosslinks with a score better than E^-7^ are shown. A complete list of identified crosslinks is provided in Supplementary Table S2.

### Crystal structure of the KKT17 N-terminal domain reveals a conserved ARM-PH module with divergent surfaces

The N-terminal regions of KKT17 and KKT18 consist of ARM and PH domains, which have weak sequence similarity to those of SYCP2 (Tromer et al., 2021) (10.4% identity and 30.6% similarity over 346 aligned positions between KKT17^10–384^ and mouse SYCP2^1–390^). Using X-ray crystallography, we determined the structure of the KKT17 N-terminal domain at 3.0 Å resolution (Figure 3). The ARM domain (residues 10–270) consists of 18 helices, and the PH domain (271–384) consists of eight β strands, one intervening short helix, and two C-terminal helices. A Foldseek search (van Kempen et al., 2024) of the AlphaFold database AFDB-Proteome (Varadi et al., 2024) with the KKT17 crystal structure retrieved kinetoplastid KKT17 and KKT18 orthologs as the top hits, followed by mouse SYCP2 and SYCP2-like, the only other hits that aligned across both the ARM and PH domains. The N-terminal domain of KKT17 superimposed onto that of an AlphaFold model of *T. brucei* KKT18 with an RMSD of 2.2 Å over 281 Cα atoms (Figure S4A), and onto the crystal structure of the mouse SYCP2 N-terminal domain (Feng et al., 2017) with an RMSD of 3.7 Å over 229 Cα atoms (Figure 3A). These analyses confirm the structural similarity between KKT17 and SYCP2.

**Figure 3.**
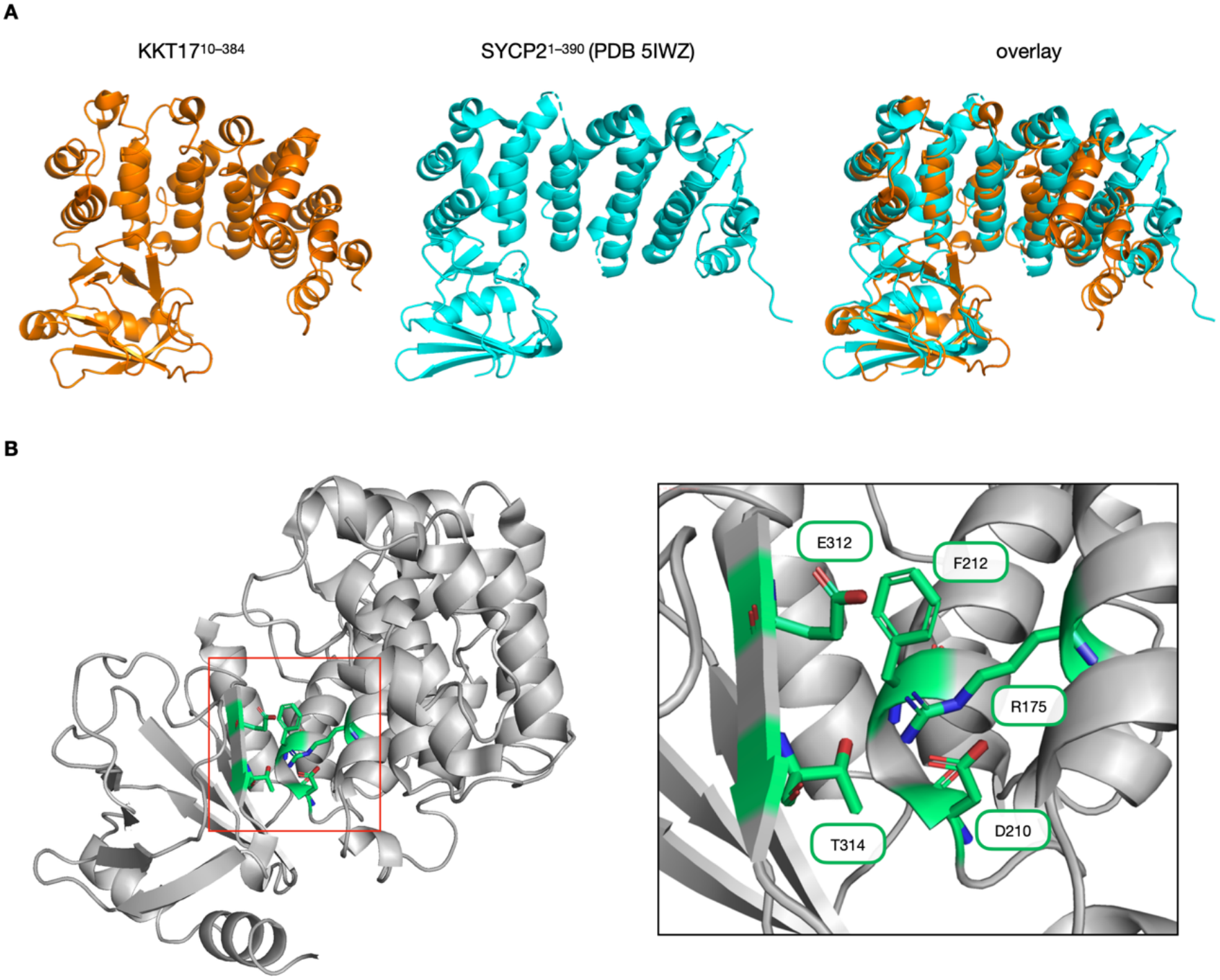
Crystal structure of the KKT17 N-terminal domain. (A) Crystal structures of *T. brucei* KKT17^10–384^ (orange), mouse SYCP2^1–390^ (cyan; PDB, 5IWZ) (Feng et al., 2017), and their superposition. (B) Interface between the ARM and PH domains of KKT17, with key residues highlighted in the inset.

The ARM and PH domains pack against each other through a small, highly conserved interface (Figure 3B). At its core, R175 of the ARM domain interacts with D210 and with T314 of the PH domain, while F212 packs against E312. Notably, R175 and D210 are invariant in KKT17 and KKT18 proteins, and T314 is nearly so (Figure S5). These contacts are part of a buried cluster of polar residues (Y160, Q174, R175, S208, D210, Q214, Q216, and T314), suggesting that the two domains are held in a fixed orientation. Part of this network (Q174, D210, and Q214) is shared with SYCP2, but the R175-T314 pair is specific to kinetoplastids and is conserved in KKT18 (R155 and T296 in *T. brucei*) (Figure S5).

Although the overall architecture is similar, the surfaces of these proteins differ. The N-terminal domain of SYCP2 is acidic, whereas those of KKT17 and KKT18 are close to neutral overall but carry discrete basic patches (Figure S4B). The two paralogs are basic in different places. In KKT17, the largest basic surface is on the ARM domain, formed by K186, R192, R226, and K229, which are basic in nearly all kinetoplastid orthologs. In contrast, the equivalent positions in SYCP2 are either absent or reversed in charge. KKT18 has an extended basic surface on its PH domain (R303, K306, R309, R311, R316, R350, R355, and K362), of which only four positions are basic in KKT17 (R321, K324, R334, and K369). KKT17 and KKT18 share a smaller basic patch in each domain (K186 and R192 with R166 and K172; R321, K324, R334, and K369 with R303, K306, R316, and R350).

### KKT16 dissociates from kinetochores at anaphase onset

To characterize the KKT16 complex in vivo, we performed live-cell imaging to follow its localization dynamics during mitosis. Our previous analysis suggested that the KKT16 complex starts to localize at kinetochores in S phase, whereas KKT3 localizes at kinetochores throughout the cell cycle (Akiyoshi and Gull, 2014). As expected, KKT3 showed a characteristic kinetochore pattern throughout mitosis (Figure 4A). By contrast, KKT16 dissociated from kinetochores at the beginning of anaphase and gradually accumulated near the spindle poles, where kinetochores are located in late anaphase (Figure 4A). KKT17 and KKT18 showed a similar localization pattern (Figure 4B). These experiments show that KKT3 remains at kinetochores in early anaphase, after the KKT16 complex has dissociated.

**Figure 4.**
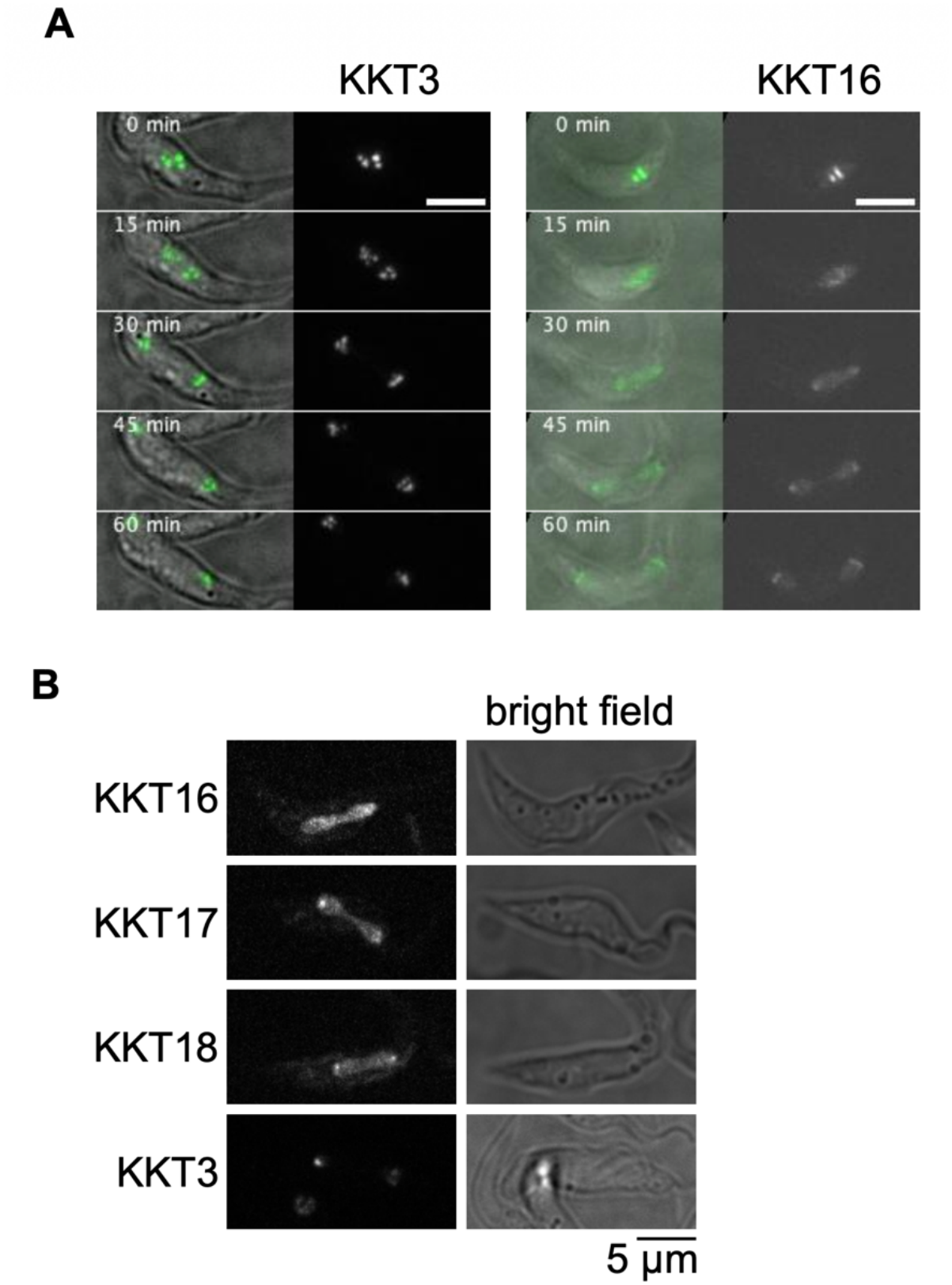
The KKT16 complex dissociates from kinetochores in early anaphase. (A) Time-lapse live-cell imaging of tdTomato-KKT3 and YFP-KKT16. Time 0 min corresponds to metaphase. (B) Live-cell imaging of anaphase cells. YFP-KKT16, YFP-KKT17, and YFP-KKT18 show a diffuse nuclear signal, whereas KKT3 remains at kinetochores. Scale bars, 5 µm. Cell lines: BAP162, BAP164, BAP167, and BAP1332.

### Localization hierarchy within the KKT16 complex

To investigate the importance of the KKT16 complex, we next performed RNAi-mediated knockdown of KKT16, KKT17, and KKT18 (Figure 5A, S6). Depletion of each subunit caused a growth defect, indicating that KKT17 and KKT18 are not functionally redundant despite being paralogs (Figure 5B). We then examined localization dependencies among the three proteins by depleting each one and monitoring the localization of the other two (Figure 5C). Depletion of KKT16 or KKT18 strongly reduced kinetochore localization of the other two subunits, suggesting that KKT16 and KKT18 are mutually dependent and that both are required to recruit KKT17. KKT17 depletion had little effect on KKT16 but partially mislocalized KKT18, suggesting that KKT17 is largely dispensable for KKT16 localization while contributing to the efficient kinetochore localization of KKT18. This asymmetry is largely consistent with the architecture of the complex, in which KKT16 bridges KKT17 and KKT18 (Figure 2, Figure S2, S3).

**Figure 5.**
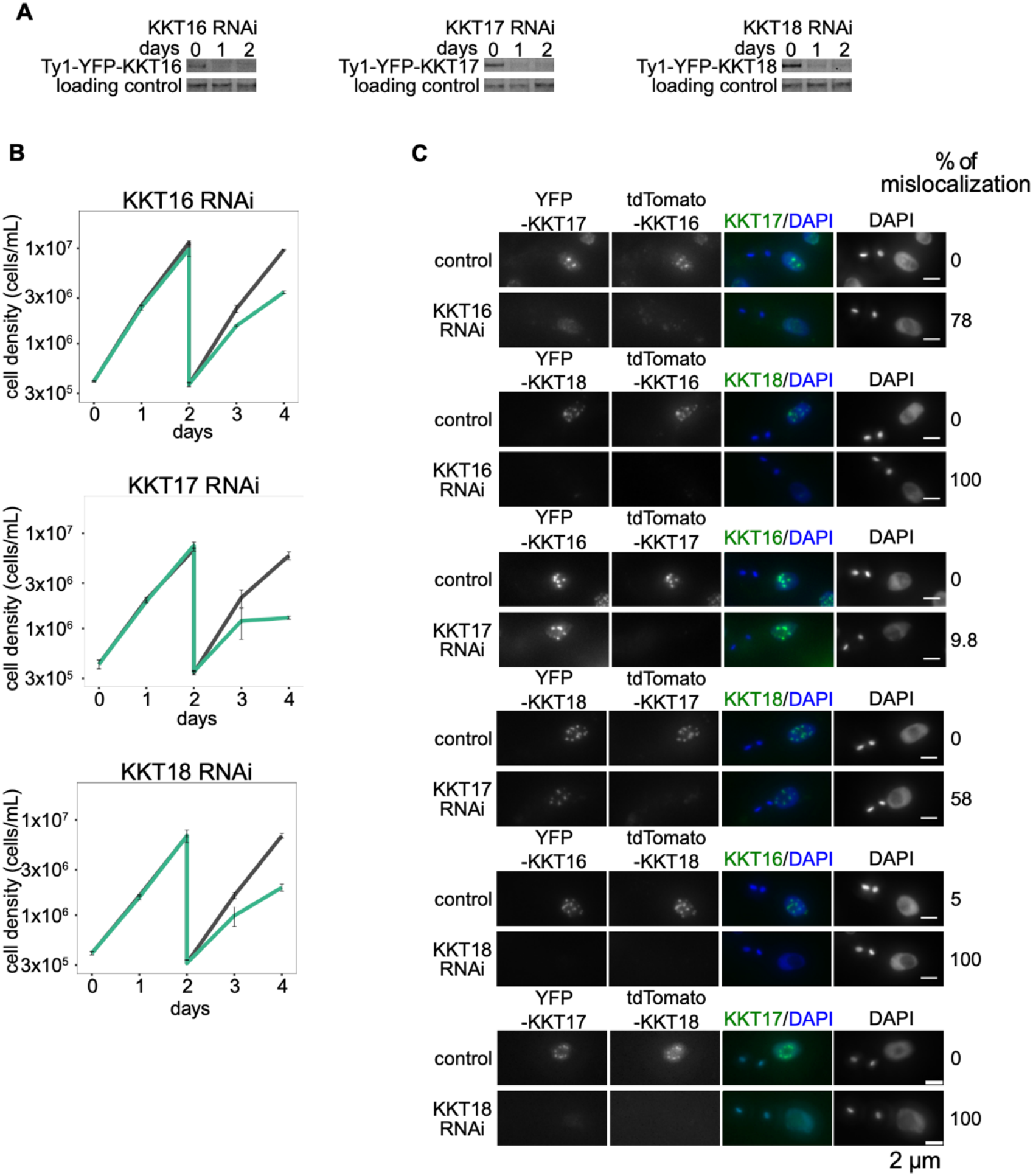
Localization hierarchy within the KKT16 complex. (A) Immunoblot of Ty1-YFP-tagged KKT16, KKT17, and KKT18 after RNAi induction, showing that RNAi efficiently depletes each protein by day 1. PFR2 was used as a loading control. Cell lines: BAP2003, BAP2121, and BAP2122. (B) Growth curves of KKT16 RNAi (top), KKT17 RNAi (middle), and KKT18 RNAi (bottom) cells. Gray lines, uninduced controls; green lines, RNAi-induced cultures. Cultures were diluted at day 2. Average of three independent experiments. Error bars = SD. Cell lines as in (A). (C) Left: Depletion of the target proteins was confirmed by loss of the tdTomato signal. Cells were fixed at day 2. Scale bars, 2 µm. Right: % of cells with mislocalized YFP-tagged protein. n > 21 2K1N (G2 to metaphase) cells from two independent experiments. Cell lines: BAP2215–BAP2220. In all panels, RNAi was induced with 1 µg/ml doxycycline.

### The KKT16 complex is required for kinetochore localization of KKT3

We previously showed that kinetochore localization of KKT2 and KKT3 is not affected by knockdown of other constitutive kinetochore proteins (KKT4, KKT22, or KKT23) or any transient kinetochore protein tested so far (KKT1, KKT6, KKT7, KKT8, KKT10/19, KKT14, KKT24, or KKIP1) (Llauró et al., 2018; Marcianò et al., 2021). Here, we examined the localization of KKT2 and KKT3 after RNAi-mediated depletion of the KKT16 complex using the cell lines expressing YFP-KKT2 or KKT3-YFP (Marcianò et al., 2021). Kinetochore localization of KKT2 remained largely normal after KKT16 depletion (Figure 6A). By contrast, KKT3-YFP showed reduced kinetochore signal and increased diffuse nuclear signal (Figure 6B). Similar results were obtained with KKT17 and KKT18 depletion (Figure 6A, 6B). These results indicate that all three subunits of the KKT16 complex are required for proper kinetochore localization of KKT3, but not KKT2. This finding was surprising because the kinetochore localization of KKT3 is constitutive, while the localization of the KKT16 complex is transient (Figure 4) (Akiyoshi and Gull, 2014).

**Figure 6.**
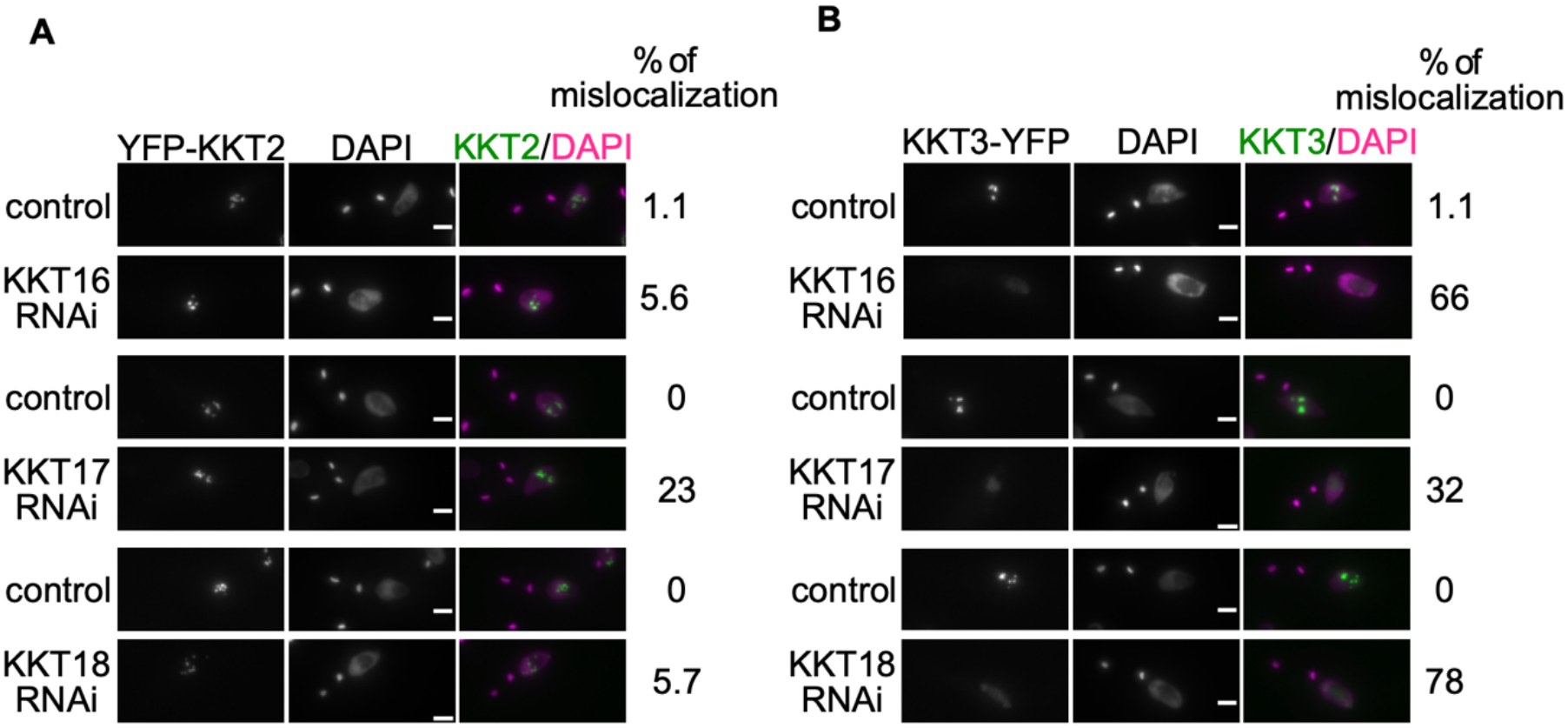
KKT16, KKT17, and KKT18 are important for KKT3 localization. (A) YFP-KKT2 remains at kinetochores after KKT16, KKT17, or KKT18 RNAi. (B) KKT3-YFP shows diffuse nuclear signal after KKT16, KKT17, or KKT18 RNAi. Cells were fixed on day3. RNAi was induced with 1 µg/ml doxycycline. Cultures were diluted at day 2. n > 27 2K1N (G2 to metaphase) cells from two independent experiments. Scale bars, 2 µm. Cell lines: BAP2009, BAP2019, BAP2112, BAP2115, BAP2118, and BAP2120.

### The KKT16 complex is important for the recruitment, not maintenance, of KKT3 at kinetochores

Although KKT3 localizes at kinetochores throughout the cell cycle, it remains unknown whether it is stably bound to kinetochores or undergoes turnover. We therefore performed pulse-chase labeling to investigate KKT3 loading and turnover. The HaloTag system allows labeling of a target during a defined time window by adding and then washing out a Halo ligand (Dean et al., 2016; Los et al., 2008). We generated cell lines in which both endogenous KKT3 alleles were tagged C-terminally with HaloTag (KKT3-Halo). Because KKT3 is essential for proliferation, the viability of these cells indicates that the fusion protein is functional. We first confirmed that two fluorescent HaloTag ligands, TMRDirect and coumarin, were cell-permeable and labeled KKT3-Halo in the nucleus efficiently. To measure KKT3 turnover, cells were pulse-labeled with TMRDirect for 1 h, washed to remove unbound ligand, and chased for 16 h in ligand-free medium (Figure 7A). Because the doubling time of the KKT3-Halo cell line is approximately 10 h, this chase spans more than one but fewer than two cell cycles. We quantified KKT3-Halo signal near the spindle poles, where kinetochores cluster during anaphase. In control cells, KKT3-Halo signal was retained at kinetochores after the 16-h chase (Figure 7B, 7C), indicating that KKT3 already bound at kinetochores persists for more than one cell cycle with little turnover. We then examined whether the KKT16 complex is required for this retention. The pre-existing pool of KKT3-Halo was not reduced upon KKT16 depletion (Figure 7B, 7C). Taken together, these results suggest that the KKT16 complex is not required to maintain KKT3 that is already bound.

**Figure 7.**
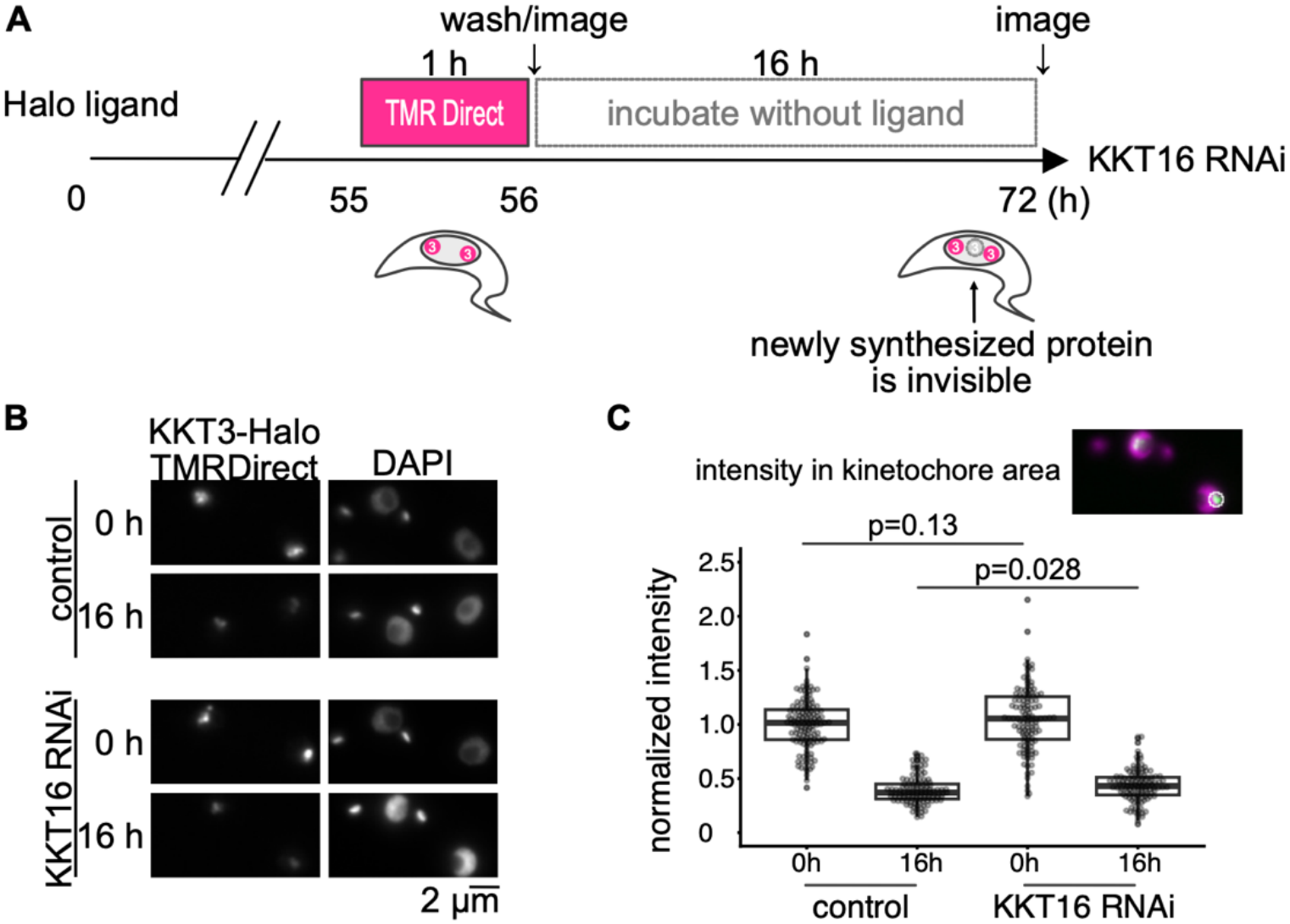
KKT3 is stably associated with kinetochores. (A) Schematic of the pulse-chase experiment. At 55 h after induction of RNAi, KKT3-Halo was pulse-labeled with HaloTag TMRDirect ligand for 1 h. Cells were then washed twice with fresh media, incubated in ligand-free media for 16 h, and fixed at 72 h after RNAi induction. RNAi was induced with 1 µg/ml doxycycline, which was maintained throughout the experiment. Uninduced cultures were used as controls. (B) Representative images of KKT3-Halo-labeled cells after KKT16 RNAi. Time indicates the time after ligand washout. Scale bar, 2 µm. (C) Total intensity within a 10-pixel-diameter circle at each spindle pole region (kinetochore area) was measured and normalized to the control mean. n = 60 anaphase cells from three independent experiments were analyzed. P values were calculated using a two-sided Student’s *t*-test. Cell line: BAP2314.

To follow the loading of newly synthesized KKT3, we labeled the existing pool of KKT3-Halo with coumarin for 1 h, washed out unbound ligand, and then pulse-labeled with TMRDirect for 1.5 h (Figure 8A). Because HaloTag labeling is covalent, all KKT3-Halo proteins present before the washout were blocked by coumarin. Therefore, only KKT3-Halo proteins synthesized after the washout were labeled with TMRDirect. The coumarin signal was masked by the strong DAPI signal and was not detectable with our microscope setup. We observed nascent KKT3-Halo signal at kinetochores in G2, metaphase, anaphase, and weakly in S phase (Figure S7), implying that KKT3 is loaded onto kinetochores from S phase onwards. Under KKT16 depletion, newly synthesized KKT3 signal was reduced at kinetochores (Figure 8B, 8C). Together with the pulse-chase experiment, this result indicates that the KKT16 complex is important for loading newly synthesized KKT3 onto kinetochores but not for maintaining KKT3 that is already bound.

**Figure 8.**
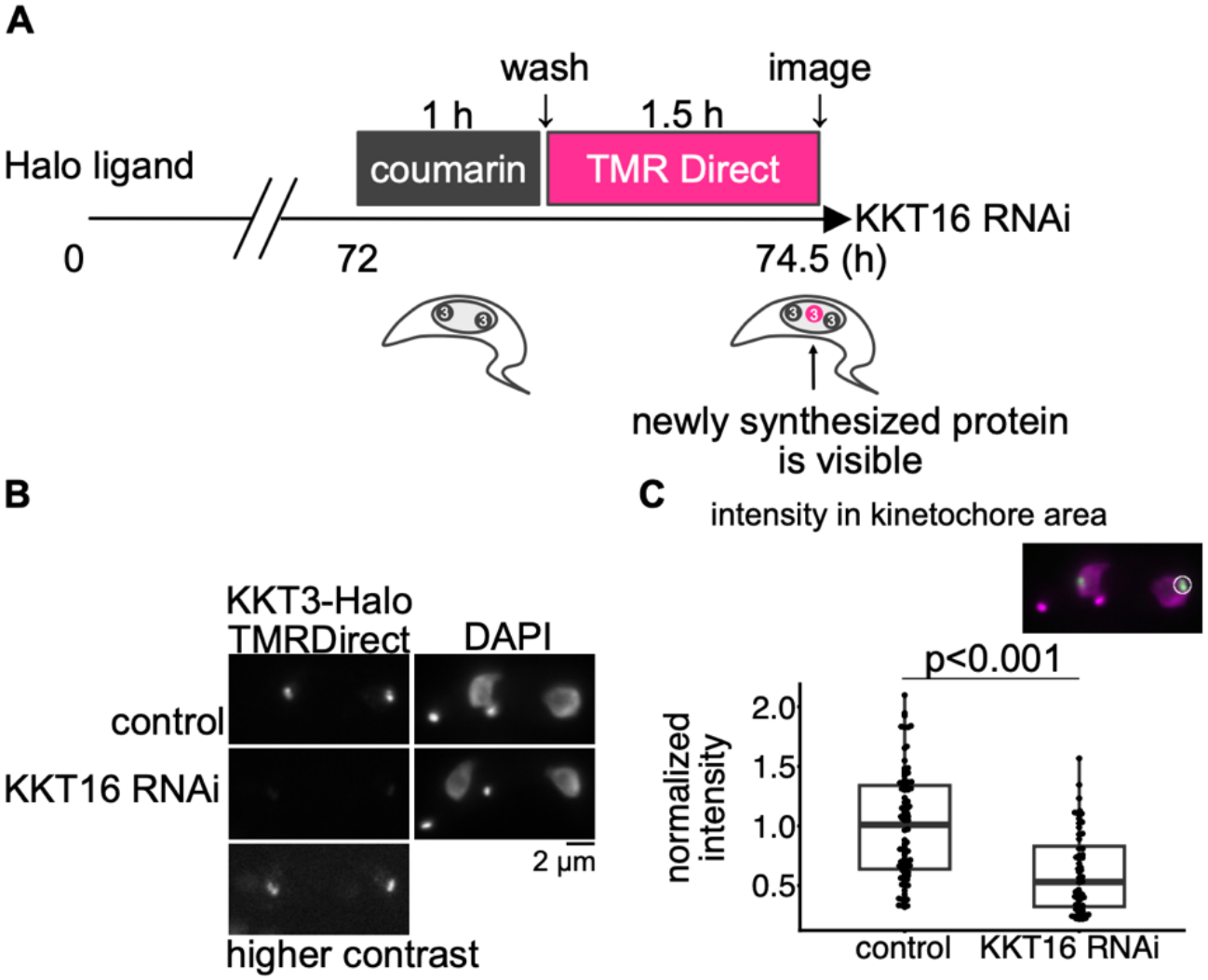
The KKT16 complex is important for the loading of KKT3 onto kinetochores. (A) Schematic of the quench-pulse-chase experiment. At 72 h after RNAi induction, pre-existing KKT3-Halo was labeled with HaloTag coumarin ligand for 1 h. After washing with fresh media, cells were incubated with HaloTag TMRDirect ligand for 1.5 h and fixed for imaging. RNAi was induced with 1 µg/ml doxycycline, which was maintained throughout the experiment. Cultures were diluted at day 2. Uninduced cultures were used as controls. (B) Representative images of KKT3-Halo TMRDirect signal after KKT16 RNAi. Scale bar, 2 µm. (C) Total intensity within a 15-pixel-diameter circle at the kinetochore area was measured and normalized to the control mean. n = 74 anaphase cells from two independent experiments were analyzed. P values were calculated using a two-sided Student’s *t*-test. Cell line: BAP2314.

### Rapid depletion of KKT18 leads to gradual loss of KKT3 from kinetochores

The auxin-inducible degron 2 (AID2) system has recently become available in *T. brucei*, which enables more rapid depletion of a target protein compared to RNAi (Klein et al., 2026; Yesbolatova et al., 2020). We generated a cell line in which both alleles of KKT18 were tagged with AID at the N-terminus. Upon addition of the auxin analog 5-phenyl-IAA, a severe cell growth defect was observed in this cell line (Figure 9A). Depletion of KKT18 peaked 6 h after adding 5-phenyl-IAA, whereas the amount of KKT3 protein did not noticeably change after the KKT18 depletion (Figure 9B, S8). Interestingly, at 6 h after induction of KKT18 depletion, the majority of KKT3 still localized at kinetochores (Figure 9C, 9D). By 24 h, KKT3 showed a more diffuse signal inside the nucleus (Figure 9C, 9D). These data corroborate the RNAi experiments and show that KKT18 is required for KKT3 localization. Furthermore, the gradual loss of KKT3 over 24 h, rather than an immediate decrease, is consistent with a defect in loading new KKT3 rather than in retaining the protein already bound.

**Figure 9.**
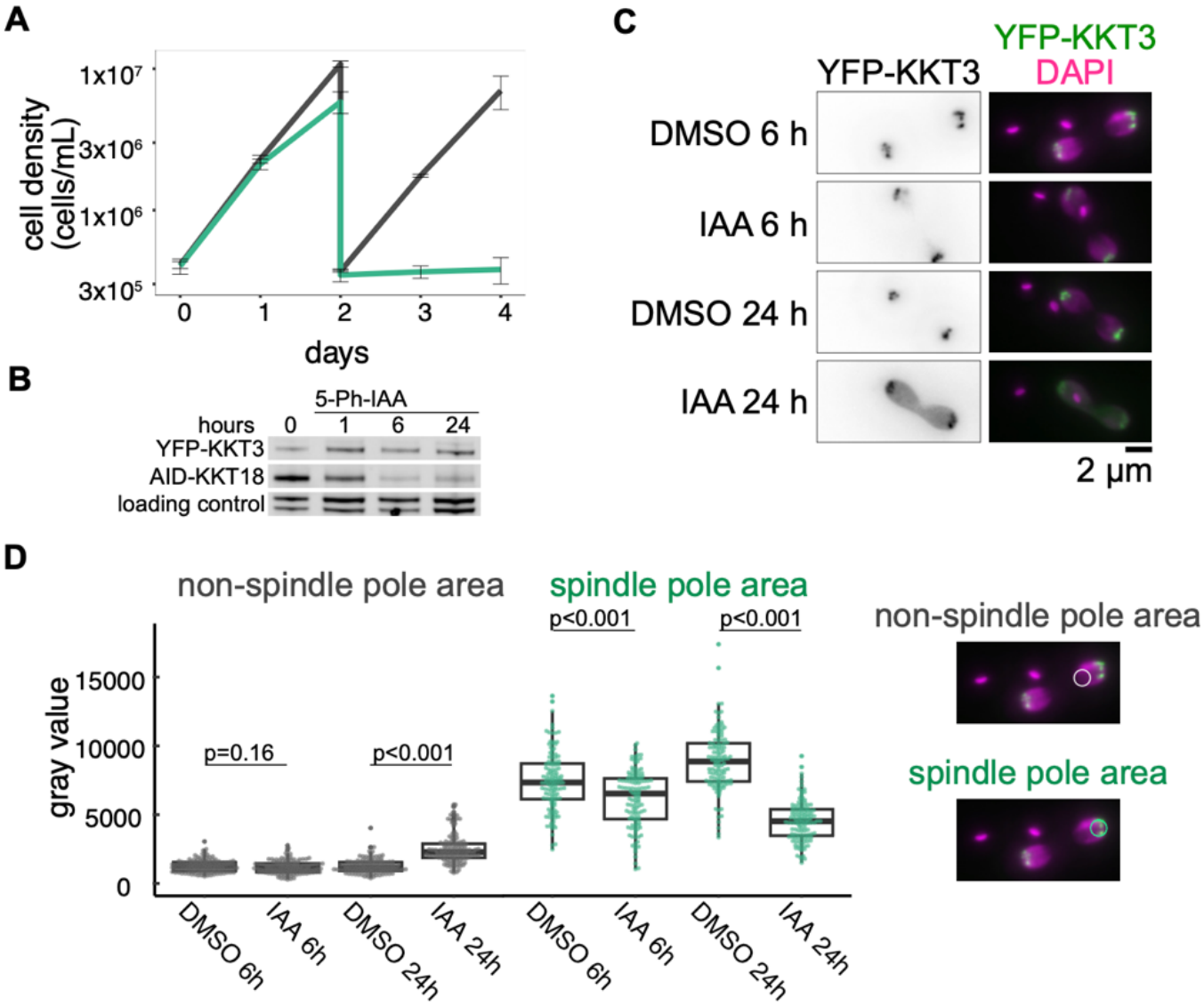
Rapid depletion of KKT18 leads to gradual loss of KKT3 from kinetochores. (A) Growth curve of AID-KKT18 cells. Gray line, DMSO control; green line, 5-Ph-IAA-treated cultures. Protein degradation was induced with 50 µM 5-Ph-IAA. Cultures were diluted at day 2. Average of three independent experiments. Error bars = SD. (B) Immunoblot of AID-KKT18 and YFP-KKT3 after 5-Ph-IAA addition. AID-KKT18 was maximally reduced by 6 h, whereas KKT3 levels remained largely unchanged. PFR2 was used as a loading control. (C) Representative images of YFP-KKT3 in cells fixed at the indicated timepoints after 5-Ph-IAA addition. Scale bar, 2 µm. (D) Quantification of YFP-KKT3 at kinetochores, measured as the mean gray value within the selected areas. Background, measured as the mean gray value of a 10-pixel-diameter circle outside the cell in each condition, was subtracted. n = 60 anaphase cells from three independent experiments were analyzed. P values were calculated using a two-sided Student’s *t*-test. Cell line: BAP3283.

## Discussion

An outstanding question in kinetoplastid biology is how kinetoplastids specify kinetochore position without relying on the centromere-specific histone H3 variant CENP-A. Previous studies showed that, among the six constitutive kinetochore proteins, the two homologous kinetochore proteins KKT3 and KKT2 sit at the top of the kinetochore assembly hierarchy (Marcianò et al., 2021). In this study, we have demonstrated that the KKT16 complex, which does not localize at kinetochores throughout the cell cycle, is essential for ensuring the kinetochore localization of KKT3. The fact that KKT3 mainly uses its centromere localization domain for kinetochore localization (Marcianò et al., 2021) suggests that the KKT16 complex promotes loading of the KKT3 centromere localization domain onto centromeres. Notably, kinetochore localization of KKT2 was largely unaffected by depletion of the KKT16 complex. This difference could be explained by the observation that unlike KKT3 whose localization depends solely on its centromere localization domain, KKT2 has multiple domains that can promote its localization (Marcianò et al., 2021).

In organisms that have canonical kinetochores (e.g. humans and yeasts), a significant distance is found between bi-oriented sister kinetochores (Joglekar et al., 2009; Wan et al., 2009). By contrast, sister kinetochores in kinetoplastids sit back-to-back (Ogbadoyi et al., 2000; Solari, 1995), resembling the synaptonemal complex (Tromer et al., 2021). What links the sister kinetochores remains unclear. In eukaryotes, duplicated sister chromatids are held by cohesin, which is cleaved by separase during anaphase (Nasmyth and Haering, 2009). *T. brucei* has cohesin (Gluenz et al., 2008) and separase (Bessat and Ersfeld, 2009). ChIP-seq analysis of the cohesin subunit SCC1 showed a peak at *T. brucei* centromeres (Antunes et al., 2025; Müller et al., 2018). Given that cohesin plays a crucial role in recruiting axial element proteins during meiosis (Adams and Davies, 2023) and that the KKT16 complex is a divergent homolog of SYCP2/3 (Tromer et al., 2021), we speculate that the KKT16 complex might associate with cohesin and make a local “synapsis”-like connection between sister kinetochores. In fact, the observed dissociation of the KKT16 complex at the onset of anaphase could be explained if cohesin is involved in recruitment of the KKT16 complex so that cohesin cleavage at anaphase onset dissociates the KKT16 complex from centromeres. Further investigation of the relationship between cohesin and kinetochores will be important to understand the overall organization of centromeres and kinetochores in *T. brucei*.

KKT16 and KKT17/KKT18 are distantly related to SYCP3 and SYCP2 (Tromer et al., 2021). Our biochemical analyses suggest that the coiled-coil domains of KKT16, KKT17, and KKT18 form a heterotrimer. Like SYCP2, KKT17 and KKT18 have tandem ARM and PH domains in their N-terminal region. PH domains were first characterized as phospholipid-binding modules but many instead mediate protein-protein interactions, and several histone chaperones use them to bind histones (Scheffzek and Welti, 2012). For example, Rtt106 (Su et al., 2012), Spt16 (Kemble et al., 2013), and SSRP1 (Liu et al., 2020; Marcianò et al., 2018) contain PH domains that interact with histone H3-H4. Although SYCP2 has not been shown to bind histones directly, we speculate that the KKT16 complex interacts with histones through the PH domains of KKT17 and KKT18 to promote the recruitment of KKT3 to centromeres. Understanding how the KKT16 complex recruits KKT3 will be key to revealing the kinetochore specification mechanism in kinetoplastids, and may also shed light on how SYCP2 and SYCP3 function in the synaptonemal complex.

## Materials and methods

### Primers and plasmids

Primers, plasmids, and synthetic DNA fragments used in this study are described in Supplementary Table S1.

### Purification of KKT16

*E. coli* BL21(DE3) cells were transformed with approximately 100 ng of plasmid DNA (pBA2496) and cultured overnight in 50 ml of 2×TY medium supplemented with 50 µg/ml kanamycin at 37 °C. The following morning, each of six 1 l cultures of 2×TY medium containing 50 µg/ml kanamycin was inoculated with 5 ml of the overnight culture. Cultures were grown at 37 °C with shaking at 200 rpm until an OD_600_ of approximately 0.8 was reached. Protein expression was induced by addition of 0.2 mM IPTG, followed by incubation for approximately 16 h at 20 °C. Cells were harvested by centrifugation at 3,400 g for 15 min at 4 °C and resuspended in 200 ml of lysis buffer (50 mM sodium phosphate pH 7.5, 500 mM NaCl, 5 mM imidazole and 10% glycerol) supplemented with protease inhibitors (20 µg/ml leupeptin, 20 µg/ml pepstatin, 20 µg/ml E-64 and 0.4 mM PMSF), benzonase nuclease (500 U/l) and 0.5 mM TCEP. All subsequent purification steps were performed at 4 °C. Cells were disrupted mechanically using a French press (one passage at 20,000 psi), and the soluble fraction was obtained by centrifugation at 48,000 g for 30 min. The supernatant was loaded onto 5 ml TALON resin (Takara Bio) pre-equilibrated with lysis buffer with 0.5 mM TCEP. The resin was washed with approximately 300 ml of the lysis buffer with 0.5 mM TCEP and bound proteins were eluted with 50 mM sodium phosphate pH 7.5, 500 mM NaCl, 10% glycerol, 250 mM imidazole and 0.5 mM TCEP. The 6His tag was removed by incubation with TEV protease at a 1:50 (w/w) ratio overnight during dialysis against 25 mM sodium phosphate, 250 mM NaCl, 5% glycerol, 5 mM imidazole and 0.5 mM TCEP. The sample was subsequently diluted with buffer A (25 mM HEPES pH 7.5, 0.5 mM TCEP) to a final NaCl concentration of 50 mM and immediately passed through a 0.22-µm filter unit (Millipore). The filtered sample was loaded onto a 6-ml RESOURCE Q column (Cytiva) pre-equilibrated with buffer A and eluted using a gradient of buffer B (25 mM HEPES pH 7.5, 1 M NaCl and 0.5 mM TCEP). Fractions containing KKT16 were pooled and concentrated to approximately 2.5 ml using a 3-kDa Amicon concentrator (Millipore). The concentrated sample was further purified by size-exclusion chromatography on a Superdex 200 16/60 column (Cytiva) and buffer-exchanged into 25 mM HEPES pH 7.5, 150 mM NaCl and 0.5 mM TCEP. Fractions containing KKT16 were pooled (final concentration of 1.7 mg/ml), flash-frozen in liquid nitrogen and stored at −70 °C.

### Large scale purification of 6His-KKT16-17 complex

Purification of the KKT16-17 complex (pBA2560) was performed as described above for KKT16, with the following modifications. The complex was expressed in Rosetta 2(DE3)pLysS cells at 16 °C. The 6His-tag on KKT16 was not removed by TEV protease. Following elution from the TALON resin, the sample was concentrated and directly loaded onto a Superdex 200 16/60 column, omitting the dialysis and ion exchange chromatography steps.

### Purification of 6His-KKT16; 6His-KKT16-18; 6His-KKT16-17-18; 6His-KKT16-17; KKT17-18

*E. coli* Rosetta 2(DE3)pLysS cells were transformed with approximately 100 ng of corresponding plasmid DNA and cultured overnight in 5 ml of 2×TY medium supplemented with appropriate antibiotics at 37 °C. The following morning, 1 l of 2×TY medium containing antibiotics was inoculated with 5 ml of the overnight culture. Cultures were grown at 37 °C with shaking at 200 rpm until an OD_600_ of approximately 0.8 was reached. Protein expression was induced by addition of 0.2 mM IPTG, followed by incubation for approximately 16 h at 16 °C. Cells were harvested by centrifugation at 3,400 g for 15 min at 4 °C and resuspended in 10 ml of lysis buffer (50 mM sodium phosphate pH 7.5, 500 mM NaCl, 5 mM imidazole and 10% glycerol) supplemented with protease inhibitors (20 µg/ml leupeptin, 20 µg/ml pepstatin, 20 µg/ml E-64 and 0.4 mM PMSF) and 0.5 mM TCEP. All subsequent purification steps were performed at 4 °C. Cells were disrupted by sonication (4 rounds of 15 s pulse and 60 s pause), and the soluble fraction was obtained by centrifugation at 48,000 g for 30 min. The supernatant was loaded onto 0.375 ml TALON resin (Takara Bio) pre-equilibrated with lysis buffer with 0.5 mM TCEP. The resin was washed five times with 10 ml of the lysis buffer with 0.5 mM TCEP and bound proteins were eluted with 50 mM sodium phosphate pH 7.5, 500 mM NaCl, 10% glycerol, 250 mM imidazole and 0.5 mM TCEP. Eluted proteins were flash frozen in liquid nitrogen and stored at −70 °C.

### Purification of KKT17^CC^ and KKT18^CC^

*E. coli* BL21(DE3) cells were transformed with approximately 100 ng of corresponding plasmid DNA and cultured overnight in 5 ml of 2×TY medium supplemented with 50 µg/ml kanamycin at 37 °C. The following morning, 1 l of 2×TY medium containing 50 µg/ml kanamycin was inoculated with 5 ml of the overnight culture. Cultures were grown at 37 °C with shaking at 200 rpm until an OD_600_ of approximately 0.7 was reached. Protein expression was induced by addition of 0.2 mM IPTG, followed by incubation for approximately 16 h at 20 °C and 16 °C for KKT17^CC^ and KKT18^CC^, respectively. Cells were harvested by centrifugation at 3,400 g for 15 min at 4 °C and resuspended in 10 ml of lysis buffer (50 mM sodium phosphate pH 7.5, 500 mM NaCl, 5 mM imidazole and 10% glycerol) supplemented with protease inhibitors (20 µg/ml leupeptin, 20 µg/ml pepstatin, 20 µg/ml E-64 and 0.4 mM PMSF) and 0.5 mM TCEP. All subsequent purification steps were performed at 4 °C. Cells were disrupted by sonication (4 rounds of 15 s pulse and 60 s pause), and the soluble fraction was obtained by centrifugation at 48,000 g for 30 min. The supernatant was loaded onto 0.375 ml TALON resin (Takara Bio) pre-equilibrated with lysis buffer with 0.5 mM TCEP. The resin was washed five times with 10 ml of the lysis buffer with 0.5 mM TCEP and bound proteins were eluted with 50 mM sodium phosphate pH 7.5, 500 mM NaCl, 10% glycerol, 250 mM imidazole and 0.5 mM TCEP. KKT17^CC^ (2.9 mg/ml) and KKT18^CC^ (3.4 mg/ml) samples were flash frozen in liquid nitrogen and stored at −70 °C. KKT18^CC^ used for crosslinking mass spectrometry (XL-MS) was further purified and buffer-exchanged by size-exclusion chromatography on a Superdex 200 16/60 column (Cytiva) pre-equilibrated with 25 mM HEPES pH 7.5, 150 mM NaCl and 0.5 mM TCEP.

### Size-exclusion chromatography of KKT16-17 + KKT18^CC^

To assess complex formation between KKT16-17 complex and KKT18^CC^, 200 µl of 22 µM KKT16-17 complex was mixed with 250 µl of 30 µM KKT18^CC^ and incubated on ice prior to size exclusion chromatography. The sample was loaded onto a Superdex 200 increase 10/300 GL column (Cytiva) pre-equilibrated with 25 mM HEPES pH 7.5, 150 mM NaCl and 0.5 mM TCEP and run at a flow rate of 0.5 ml/min. Protein elution was monitored at 280 and 215 nm. Absorbance at 215 nm was used in addition to 280 nm because KKT18^CC^ contains no aromatic residues. Peak fractions were analyzed by SDS-PAGE and visualized by Coomassie Brilliant Blue staining.

### Crosslinking Mass Spectrometry (XL-MS)

For crosslinking mass spectrometry (XL-MS), a 20 µl reaction containing the KKT16-17 complex and KKT18^CC^ in 25 mM HEPES pH 7.5, 150 mM NaCl and 0.5 mM TCEP was supplemented with 1 µl of BS^3^ crosslinker, prepared in water, to a final concentration of 0.87 mM. The reaction was incubated on ice for 1 h. Following crosslinking, the sample was mixed with Laemmli sample buffer and resolved by SDS-PAGE. Proteins were visualized by Coomassie Brilliant Blue staining and bands corresponding to crosslinked proteins were excised from the gel, followed by in-gel trypsin digestion and LC-MS/MS analysis using a QExactive Orbitrap Mass Spectrometer (Thermo) as described previously (Ishii et al., 2022) in the proteomics core facility at EMBL Heidelberg (https://www.embl.org/groups/proteomics/). RAW MS files were searched by the pLink2 software (Chen et al., 2019) on a FASTA database containing KKT1–25, KKIP1, KKIP5, KKIP7, AUK1, CPC1, CPC2, KIN-A, KIN-B, and alpha/beta tubulins, with carbamidomethyl cysteine set as a fixed and oxidized methionine set as variable modifications. Up to two missed cleavages were allowed. Precursor tolerance was set to 10 ppm. All the identified crosslinks are shown in Supplementary Table S2 (FDR 5%). Crosslinks were visualized using xiNET (Combe et al., 2015). All raw mass spectrometry files and custom database files used in this study have been deposited with the ProteomeXchange Consortium via the PRIDE partner repository (Deutsch et al., 2020; Perez-Riverol et al., 2019) with the dataset identifier PXD089401.

### KKT16-17^CC^-18^CC^ complex formation and size exclusion chromatography

To assess complex formation between KKT16, KKT17^CC^ and KKT18^CC^, proteins were mixed in 500 µl reactions and incubated on ice for at least 30 min prior to size exclusion chromatography. KKT16 was used at 1.7 mg/ml in 25 mM HEPES pH 7.5, 150 mM NaCl and 0.5 mM TCEP. KKT17^CC^ and KKT18^CC^ were used at 2.9 mg/ml and 3.4 mg/ml, respectively, in 50 mM sodium phosphate pH 7.5, 500 mM NaCl, 10% glycerol, 250 mM imidazole and 0.5 mM TCEP. Protein combinations were prepared as indicated in the figures. For each reaction, 83.4 µl of each protein was added when present, and the reaction volume was adjusted to 500 µl to achieve a final NaCl concentration of 150 mM. For reactions containing individual proteins, the volume corresponding to the omitted protein was replaced with 83.4 µl of protein storage buffer. Following incubation, samples were loaded onto a Superdex 200 increase 10/300 GL column (Cytiva) pre-equilibrated with 25 mM HEPES pH 7.5, 150 mM NaCl and 0.5 mM TCEP and run at a flow rate of 0.5 ml/min. Eluted fractions were analyzed by SDS-PAGE and visualized by Coomassie Brilliant Blue staining.

### Expression and purification of the KKT17 N-terminal domain

*E. coli* BL21(DE3) cells were transformed with ∼100 ng of plasmid DNA (pBA2682; KKT17^2–385^) and inoculated into 5 ml of 2×TY medium containing 50 µg/ml kanamycin and grown overnight at 37 °C. The next morning, each of the 6 l of 2×TY medium with 50 µg/ml of kanamycin was inoculated with 5 ml of the overnight culture and grown at 37 °C with shaking (200 rpm) until the OD_600_ reached ∼0.8. Protein expression was induced with 0.2 mM IPTG for ∼16 h at 20 °C.

Cells were spun down at 3,400 g at 4 °C and resuspended in 200 ml of lysis buffer (50 mM sodium phosphate, pH 7.5, 500 mM NaCl, and 10% glycerol) supplemented with protease inhibitors (20 µg/ml leupeptin, 20 µg/ml pepstatin, 20 µg/ml E-64 and 0.4 mM PMSF), benzonase nuclease (500 U/l), and 0.5 mM TCEP. All subsequent steps were performed at 4 °C. Bacterial cultures were mechanically disrupted using a French press (1 passage at 20,000 psi) and the soluble fraction was separated by centrifugation at 48,000 g for 30 min. Supernatants were loaded on 5 ml of TALON resin (Takara Bio) pre-equilibrated with lysis buffer with 0.5 mM TCEP. Next, the beads were washed with ∼300 ml of the lysis buffer with 0.5 mM TCEP and proteins were eluted with 50 mM sodium phosphate pH 7.5, 500 mM NaCl, 10% glycerol, 250 mM imidazole and 0.5 mM TCEP. To cleave off the 6His-tag, samples were incubated with TEV protease in 1:50 w/w ratio overnight while being buffer-exchanged into 25 mM sodium phosphate, 250 mM NaCl, 5% glycerol, 5 mM imidazole, and 0.5 mM TCEP by dialysis. To increase the sample purity and remove the His-tag, samples were re-loaded on TALON beads pre-equilibrated with dialysis buffer and the flow-through was collected and flash-frozen in liquid nitrogen for −70 °C storage. Next, after thawing, the sample was concentrated using 10-kD MW Amicon concentrator (Millipore), and loaded on Superdex 75 16/60 (GE Healthcare) columns to further purify and buffer exchange into 25 mM HEPES pH 7.5, 150 mM NaCl with 0.5 mM TCEP. Fractions containing KKT17 were pooled, concentrated to 15.3 mg/ml using a 10-kD MW Amicon concentrator (Millipore), and flash-frozen in liquid nitrogen for −70 °C storage.

### Crystallization

All crystals were obtained in sitting drop vapor diffusion experiments in 96-well plates, using drops of 200 nl overall volume, mixing protein and mother liquor in a 1:1 ratio. Crystals of *T. brucei* KKT17^2–385^ (15.3 mg/ml) were grown in a plate J000956 at 18 °C in Morpheus MD1-47 F11 solution (Molecular Dimensions) containing 0.1 M BICINE/Tris, pH 8.5, 0.12 M Monosaccharides (0.02 M each D-Glucose, D-Mannose, D-Galactose, L-Fucose, D-Xylose, N-Acetyl-D-Glucosamine), 20% w/v Glycerol, 10% w/v PEG 4000, prior to flash-cooling by plunging into liquid nitrogen.

### Diffraction data collection and structure determination

X-ray diffraction data from *T. brucei* KKT17^2–385^ were collected at the i04 beamline on 20/04/2022 (visit: mx23459-232), at the Diamond Light Source (Harwell, UK). Diffraction data were processed and scaled using autoPROC to 3.04 Å resolution. The structure was solved by molecular replacement using PHASER (McCoy et al., 2007), with an AlphaFold2-predicted structure of *T. brucei* KKT17^2–385^ as a model, followed by initial model building with BUCCANEER (Cowtan, 2006). Further manual model building and refinement were completed iteratively using COOT (Emsley et al., 2010) and PHENIX (Liebschner et al., 2019). Protein coordinates have been deposited in the RCSB Protein Data Bank (http://www.rcsb.org/) with accession code PDB: 34RR.

### In silico structure prediction and structural analysis

Structures and interactions were predicted with AlphaFold3 (Abramson et al., 2024). The following command was used in PyMOL (Schrödinger LLC) to map the pLDDT score onto the AlphaFold3-predicted structure models: spectrum b, rainbow_rev, maximum = 100, minimum = 50. Structural superpositions and Cα RMSD calculations were performed using the super command in PyMOL (version 3.1, Schrödinger LLC) with default parameters (five cycles of outlier rejection). Conservation of surface residues was mapped based on sequence conservation using the ConSurf server (Yariv et al., 2023) (accessed on 2026 August 9) on AlphaFold3 model of KKT17 or KKT18 N-terminal domains with custom sequence alignment files (Supplementary Data S3 and S4) or on the crystal structure of SYCP2 with default parameters. Structural homologs of KKT17 were identified using the Foldseek web server (van Kempen et al., 2024) in [3Di/AA] mode, with the KKT17 crystal structure as the query (accessed on 2026 November 30).

### Multiple sequence alignment

The protein sequences for KKT17 and KKT18 homologs were retrieved from the TriTryp database (Aslett et al., 2010), UniProt (The UniProt Consortium, 2019), or published study (Butenko et al., 2020). The multiple sequence alignments were performed with MAFFT (L-INS-i method, version 7) (Katoh and Standley, 2013) and visualized with the Clustalx coloring scheme in Jalview (version 2.11) (Waterhouse et al., 2009).

### Mass photometry

The KKT16-17-18 complex (pBA202) purified as described in Tromer et al. 2021 was subjected to size-exclusion chromatography on a Superose 6 10/300 column (Cytiva) using SEC buffer containing 25 mM HEPES pH 7.5, 150 mM NaCl and 0.5 mM TCEP. Mass photometry was conducted using a TwoMP mass photometer in conjunction with AcquireMP software (Refeyn). Before measuring samples, calibration was conducted using MassFerence P1 (Refeyn, MP-CON-41033). To prepare for measurements, a 6-well cassette (Refeyn, RD501078) was placed onto a MassGlass UC slide (Refeyn, MGUC). A drop of immersion oil (Zeiss, Immersol 518 F) was added to the lens before the slide was placed on top and secured using the provided magnets. Before each measurement, 10 µl SEC buffer was added to the respective well and ‘droplet dilution’ was used to focus. Once focussed, protein sample was diluted to 2X concentration (1/100 for MassFerence P1 calibration standard; 74 nM for pBA202) in SEC buffer and mixed by pipetting. Immediately, 10 µl of this 2X sample was added to the respective well and mixed by pipetting (final concentration 1/200 for MassFerence P1, 37 nM for pBA202). A 60 s movie was then recorded for each sample, with 3k-6k binding counts and an unbinding count <5% considered appropriate for progression to data analysis. For the data shown in Figure 1B, the binding count was 5156 and the unbinding count was 141. The calibration standard used had a binding count of 5695 and an unbinding count of 105. DiscoverMP software (Refeyn) was used to analyze the data. Molecular weight calculation was conducted automatically by comparison to the calibration standard imaged in the same session. An automated Gaussian fitting program was then conducted to identify the distinct particle populations present.

### Trypanosome cells

All cell lines used in this study were derived from *T. brucei* SmOxP927 procyclic form cells (Poon et al., 2012), except the AID strain which was derived from Lister 427 procyclic form (Klein et al., 2026) and listed in Supplementary Table S1. Cells were grown at 28 °C in SDM-79 medium (Life Technologies) supplemented with 10% (v/v) heat-inactivated fetal calf serum (Sigma) (Brun and Schönenberger, 1979) with appropriate drugs. All plasmids were linearized by *Not*I and transfected to trypanosomes by electroporation into an endogenous locus (TY-YFP tagging, TY-tdTomato tagging), or 177 bp repeats on minichromosomes (RNAi). For PCR-based tagging, 50 µl of PCR fragment was transfected to trypanosomes by electroporation into an endogenous locus. Transfected cells were selected by addition of the appropriate drug(s): 1 µg/ml puromycin (Sigma), 30 µg/ml G418 (Sigma), 45–60 µg/ml hygromycin (Sigma), 10 µg/ml blasticidin S (Insight biotechnology), 5 µg/ml phleomycin (Sigma), or 100 µg/ml nourseothricin/clonNAT (Jena Bioscience). For induction of RNAi, doxycycline (Sigma) was added to the medium to a final concentration of 1 µg/ml. Auxin-inducible degron (AID) was induced by adding 50 µM 5-Ph-IAA (MedChemExpress, #HY-134653). Cell growth was monitored using a CASY cell counter (Roche). Growth curves were made with ggplot2 (Wickham, 2016).

### HaloTag labeling

HaloTag were labeled with 1:1000 of HaloTag TMRDirect ligand or HaloTag coumarin ligand (Promega) in SDM79 with 10% FCS for 1–1.5 h at 28 °C. Cells were washed three times with fresh medium after each labeling and used for the following experiments.

### Fluorescence microscopy for fixed samples

Cells were fixed with 4% formaldehyde in PBS, then permeabilized with 0.1% NP-40 in PBS and embedded in mounting media (1% (w/v) 1,4-diazabicyclo[2.2.2]octane (DABCO), 90% glycerol, 50 mM sodium phosphate, pH 8.0) containing 100 ng/ml DAPI. Images were captured at room temperature on wide-field fluorescence microscopes. DeltaVision fluorescence microscope (Applied Precision) installed with softWoRx version 5.5 housed in the Oxford Micron facility with a CoolSNAP HQ camera using 60× objective lenses (1.42 NA) (typically 25 z sections at 0.20-μm steps). DeltaVision OMX SR housed in the Oxford Micron facility using 60× objective lenses (1.42 NA) (typically 25 z sections at 0.20-μm steps). Zeiss Axioimager.Z2 microscope (Zeiss) installed with ZEN using a Hamamatsu ORCAFlash4.0 camera with 63× objective lenses (1.40 NA) (typically 22 z sections at 0.24-μm steps). Images were analyzed by Fiji software (Schindelin et al., 2012). Box plots and Beeswarm plots were made with ggplot2 (Wickham, 2016). The lower and upper lines of boxes correspond to the first and third quartiles. The middle lines in the boxes correspond the medians. The whiskers extend up to 1.5 interquartile range.

### Live cell imaging

Cells were washed once with PBS, resuspended in PBS, and settled down on a glass slide with a gene frame seal (Gene Frame, 25 μl, 1.0 × 1.0 cm, # AB0576). Then PBS was replaced with pre-warmed SDM79 without FCS. The sample was sealed with a coverslip and imaged at room temperature (around 21 °C). Images were captured using a Perkin-Elmer Spinning Disk Confocal microscope in the Oxford Micron facility run by Volocity software with laser lines 488 nm and 561 nm, UPlanApo 100× objective lenses (1.35 NA), spinning disk confocal unit CSU-10 (Yokogawa), and EMCCD camera C9100-13 (Hamamatsu photonics) (typically 25 z sections at 0.25-µm steps, 3 min intervals). Images were analyzed by Fiji software (Schindelin et al., 2012).

### Immunoblotting

Cells were harvested by centrifugation (800 g, 5 min) and washed with PBS. The pellet was resuspended in 2× LDS sample buffer (Invitrogen) with 0.1 M DTT. Denaturation of proteins was performed for 5 min at 95 °C. Typically lysate of 2 x 10^6^ cells was loaded per well. SDS-PAGE and immunoblots were performed by standard methods using the following mouse monoclonal antibodies: BB2 (anti-Ty1, hybridoma supernatant 1: 100) (Bastin et al., 1996) for Ty1-tagged proteins, L8C4 (anti-PFR2, hybridoma supernatant 1: 1500) (Kohl et al., 1999) for a loading control, anti-GFP (TP401, rabbit polyclonal 1:2000, OriGene). Bands were visualized by IRDye 680 Goat anti-mouse secondary antibody and IRDye 800 Goat anti-rabbit secondary antibody (Licor).

## Acknowledgements

We thank Mark Carrington for providing the AID strain and plasmids, Samuel Dean for pPOT plasmids and the advice for HaloTag experiments, and Amy Barker for the live cell imaging protocol. We also thank the Proteomics Core Facility at the EMBL in Heidelberg, especially Mandy Rettel and Jennifer Schwarz, the Oxford crystallography facility manager Edward Lowe, and Micron Oxford, for their support. Bungo Akiyoshi was supported by a Wellcome Discovery Award (227243/Z/23/Z). The authors used Claude Opus 5 (Anthropic) to assist with language editing. The authors wrote the manuscript, checked all AI-assisted output, and take full responsibility for the content.

## Author contributions

M.I. performed all the trypanosome experiments. P.L. performed biochemical reconstitution of the KKT16 complex. W.A. and G.M. solved the crystal structure of the KKT17 N-terminal domain and analyzed it. S.J.P.T. performed mass photometry analysis. B.A. analyzed protein sequences and structures of KKT17, KKT18, and SYCP2. M.I., P.L., and B.A. wrote the manuscript with input from all authors.

## Rights retention

This research was funded in whole, or in part, by the Wellcome Trust (227243/Z/23/Z). For the purpose of open access, the author has applied a CC BY public copyright licence to any Author Accepted Manuscript version arising from this submission.

## Supplemental figures and legends

**Figure S1.**
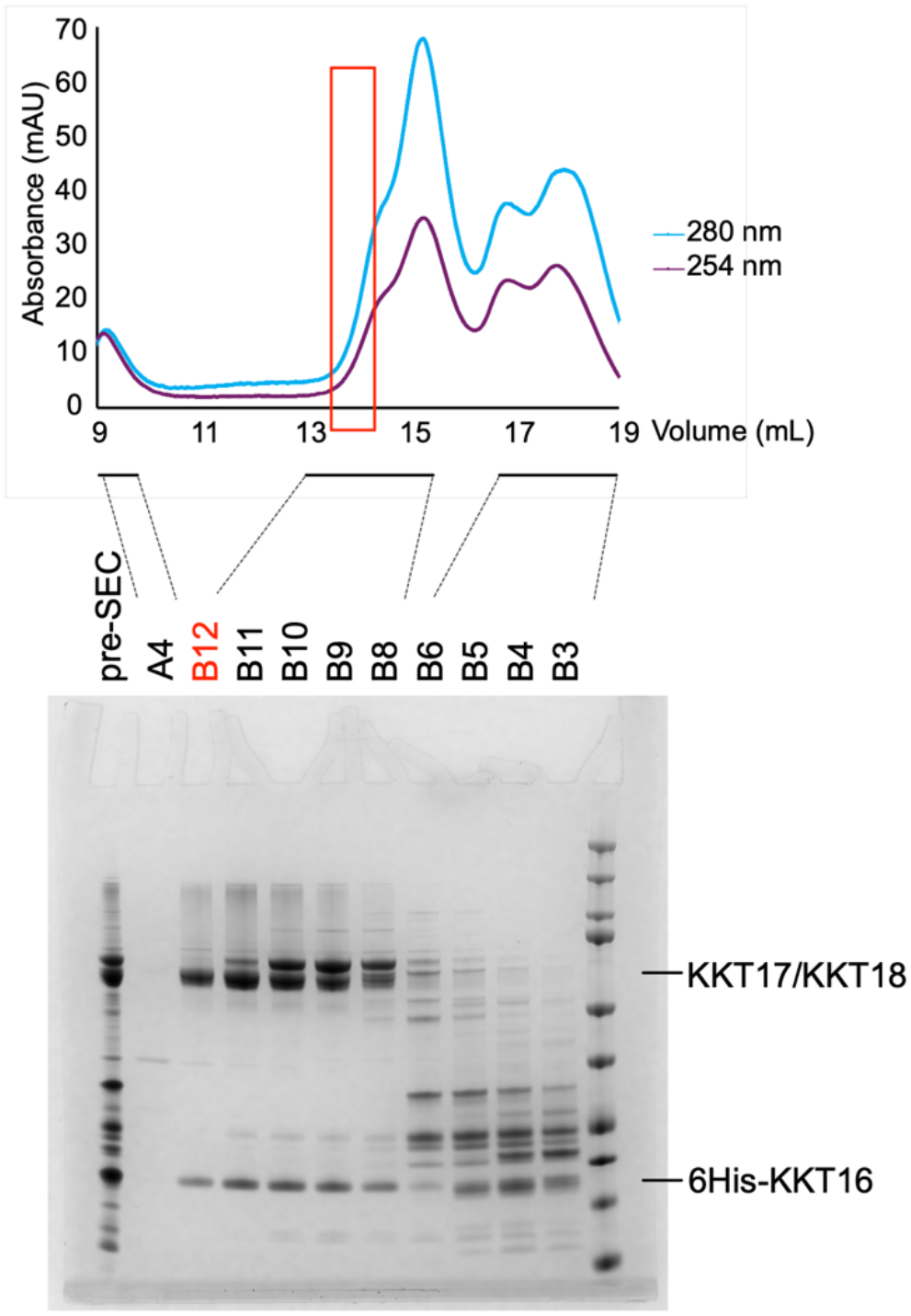
Size-exclusion chromatography of the KKT16 complex (figure supplement for Figure 1). SEC of 6His-KKT16/KKT17/KKT18, with SDS-PAGE analysis of the corresponding fractions. Fraction B12 was concentrated to 0.75 mg/mL and used for mass photometry analysis in Figure 1B.

**Figure S2.**
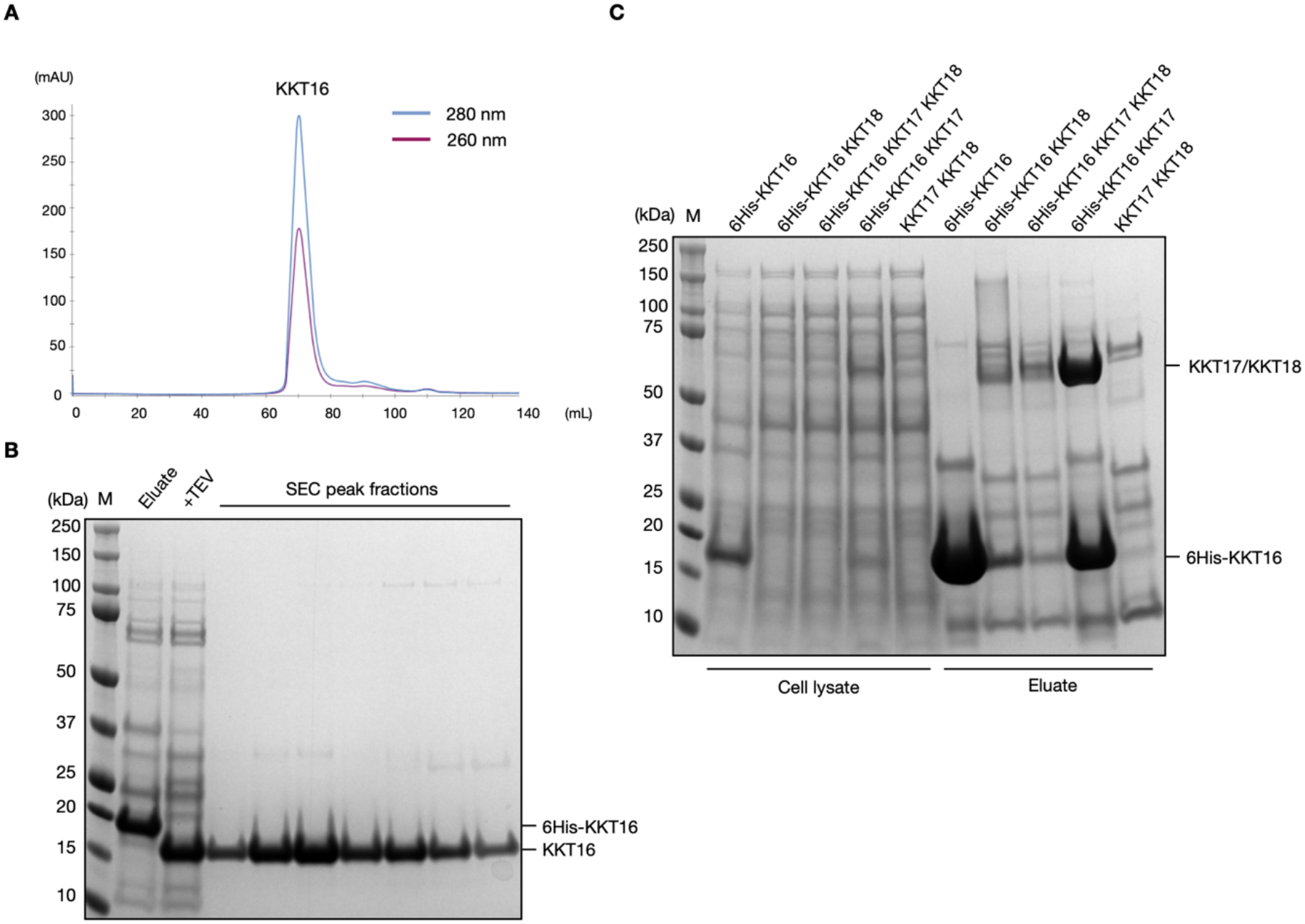
KKT16 interacts with KKT17 (figure supplement for Figure 2). (A) SEC of KKT16. Note that no evidence of large assemblies was observed. (B) SDS-PAGE analysis of the corresponding fractions. (C) The indicated proteins were co-expressed and purified from *E. coli* and used for the SEC analysis in Figure 2.

**Figure S3.**
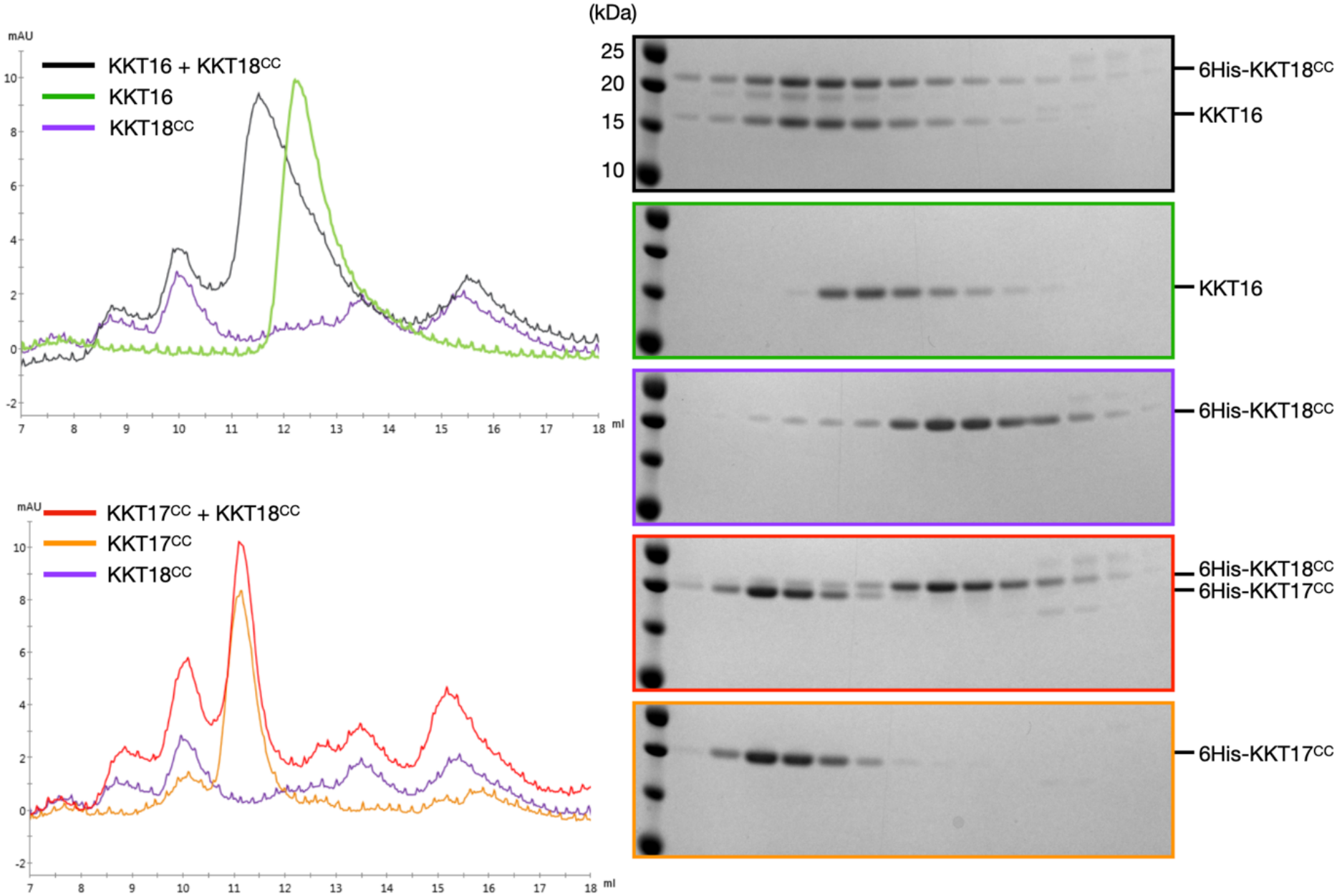
KKT18^CC^ interacts with KKT16 (figure supplement for Figure 2). Recombinant proteins were mixed and analyzed by SEC. The corresponding SDS-PAGE gels are shown. Note that KKT18^CC^ co-migrates with KKT16, not with KKT17^CC^, under the condition used.

**Figure S4.**
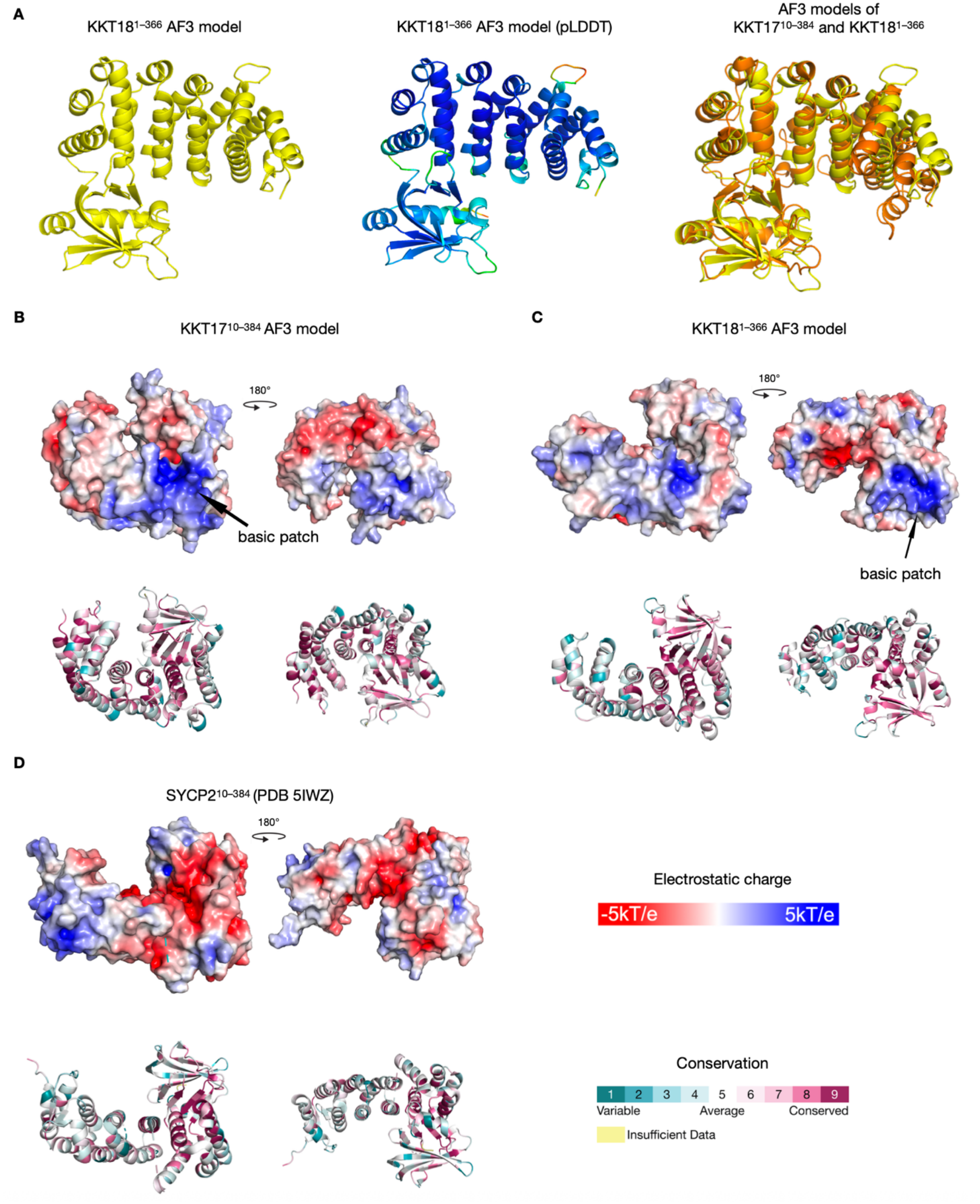
Structural comparison of KKT17, KKT18, and SYCP2 (figure supplement for Figure 3). (A) AlphaFold3-predicted structure of KKT18^1–366^ shown as a cartoon (left) and colored by its pLDDT score (middle), and its superposition with the AlphaFold3-predicted structure of KKT17^10–384^ (right). Regions with pLDDT > 70 (blue and cyan) are predicted with reasonable confidence, while regions with pLDDT < 50 (red) have low confidence. (B–D) Top: electrostatic surface potential of KKT17^10–384^ (B), KKT18^1–366^ (C), and mouse SYCP2^1–390^ (D; PDB 5IWZ) (Feng et al., 2017), calculated using Adaptive Poisson-Boltzmann Solver (Jurrus et al., 2018). Bottom: cartoon representation of each structure colored according to sequence conservation, calculated using the ConSurf server (Yariv et al., 2023).

**Figure S5.**
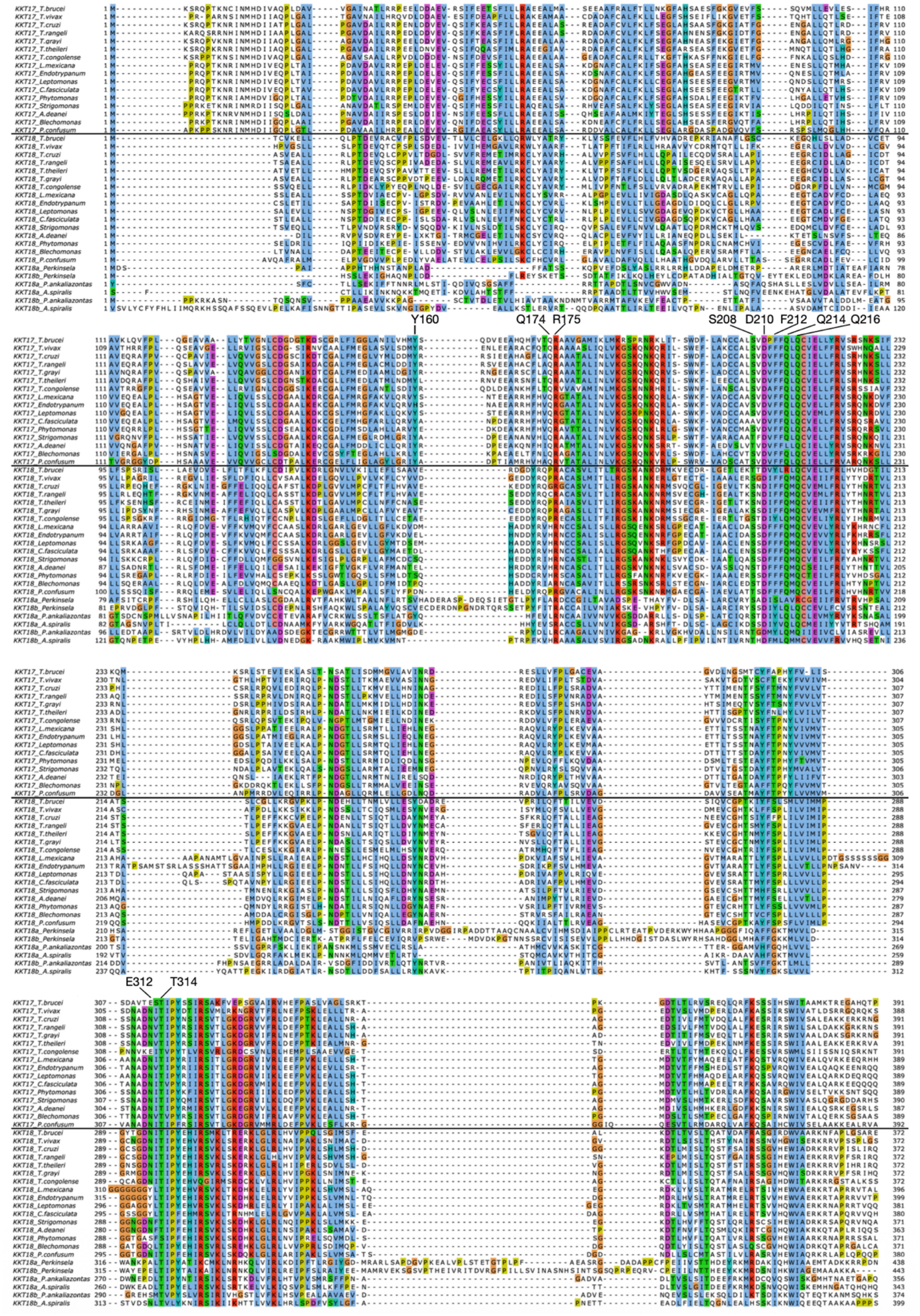
Multiple sequence alignment of KKT17 and KKT18 orthologs in kinetoplastids (figure supplement for Figure 3). Key residues at the interface between the ARM and PH domains are labeled.

**Figure S6.**
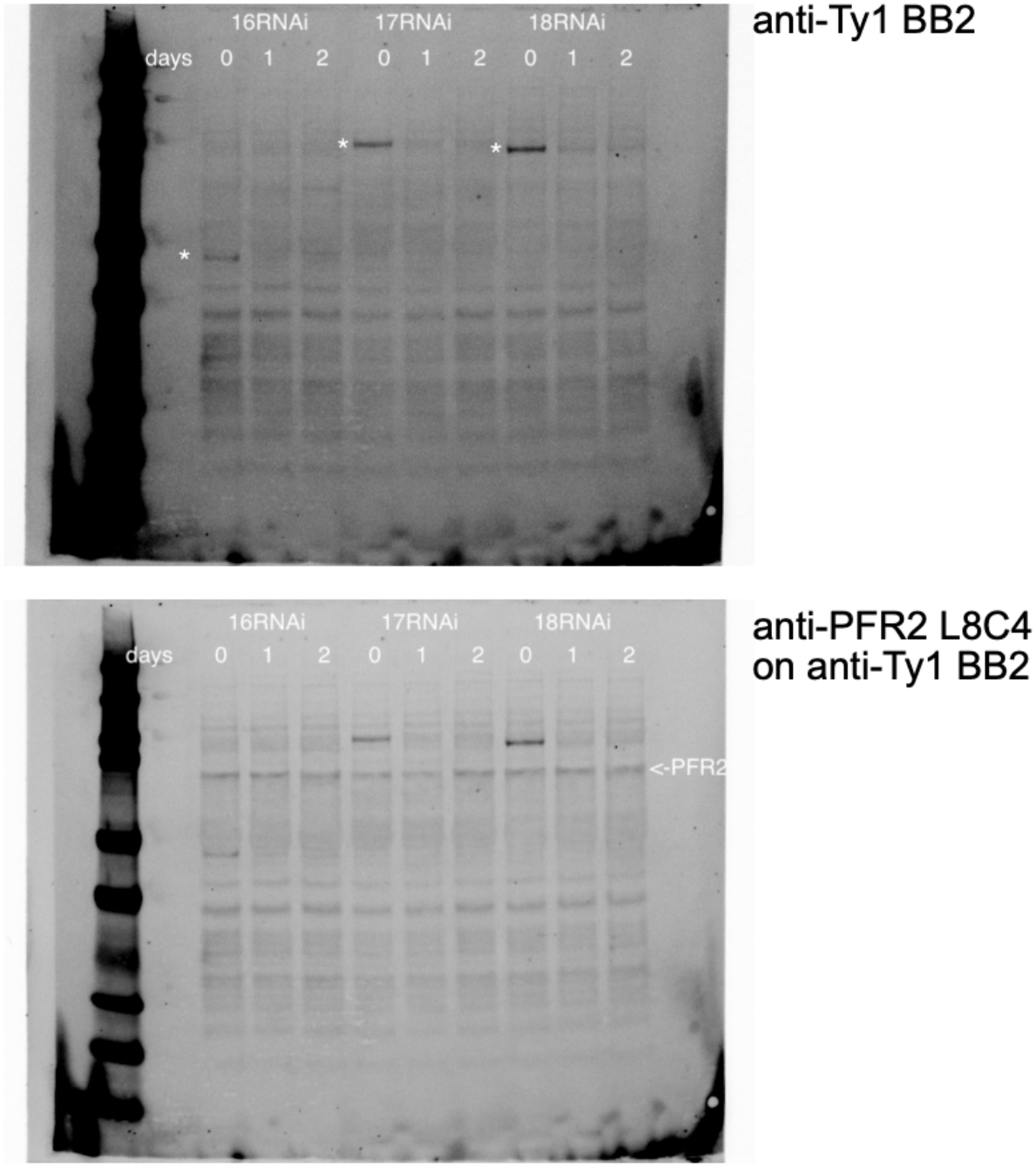
Uncropped immunoblots (figure supplement for Figure 5). Full, uncropped immunoblots corresponding to the cropped images in Figure 5A. The membrane was first probed with anti-Ty1 antibody (top) and then re-probed with anti-PFR2 antibody (bottom).

**Figure S7.**
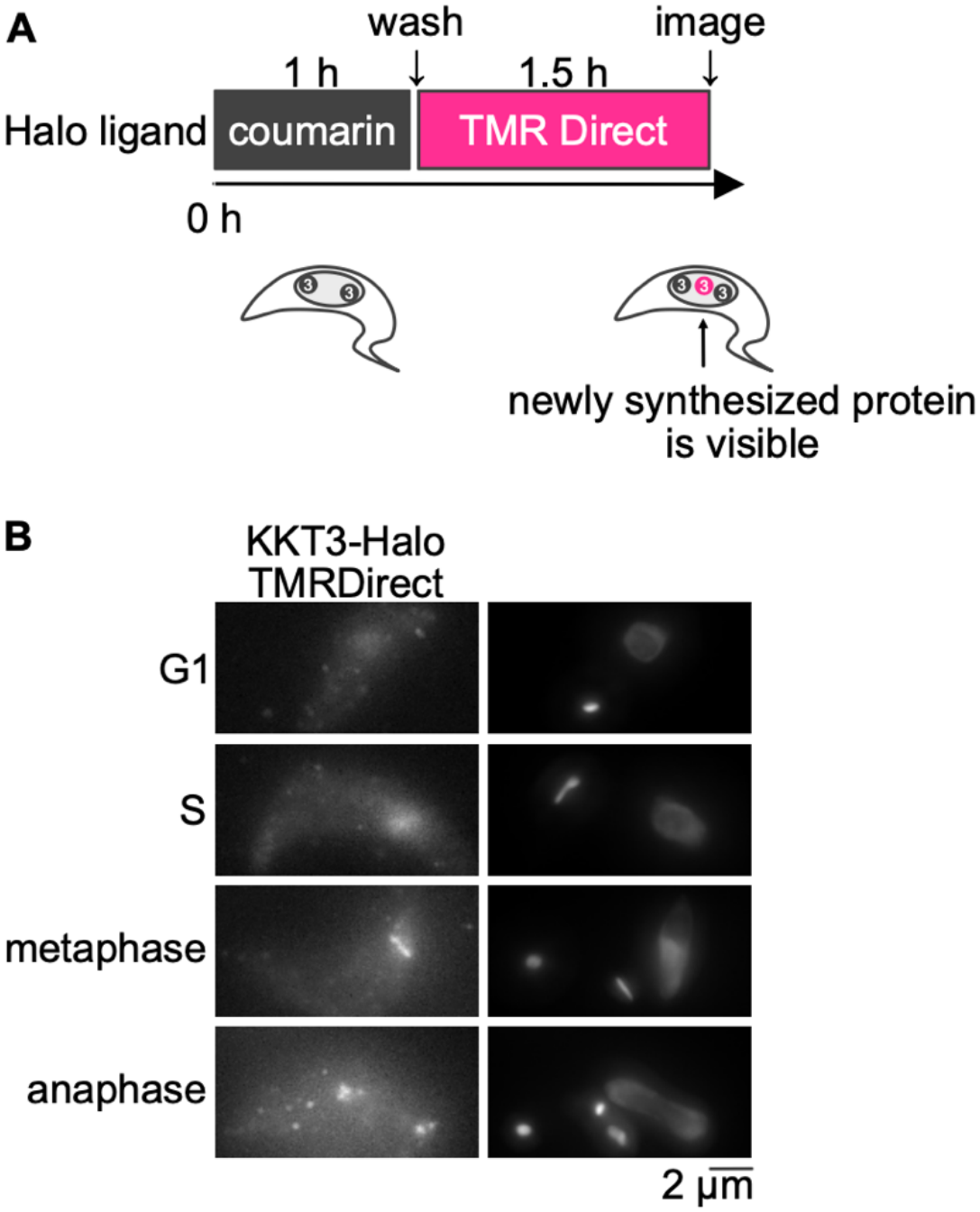
Newly synthesized KKT3 is detected at kinetochores from S phase to anaphase. (figure supplement for Figure 8). (A) Schematic of the quench-pulse-chase experiment. Pre-existing KKT3-Halo was labeled with HaloTag coumarin ligand for 1 h. After washing with fresh media, cells were incubated with HaloTag TMRDirect ligand for 1.5 h and fixed for imaging. (B) New synthesized KKT3-Halo labeled with TMRDirect was visible in cells from S phase to anaphase cells. Scale bar, 2 µm. Cell line: BAP2275c1.

**Figure S8.**
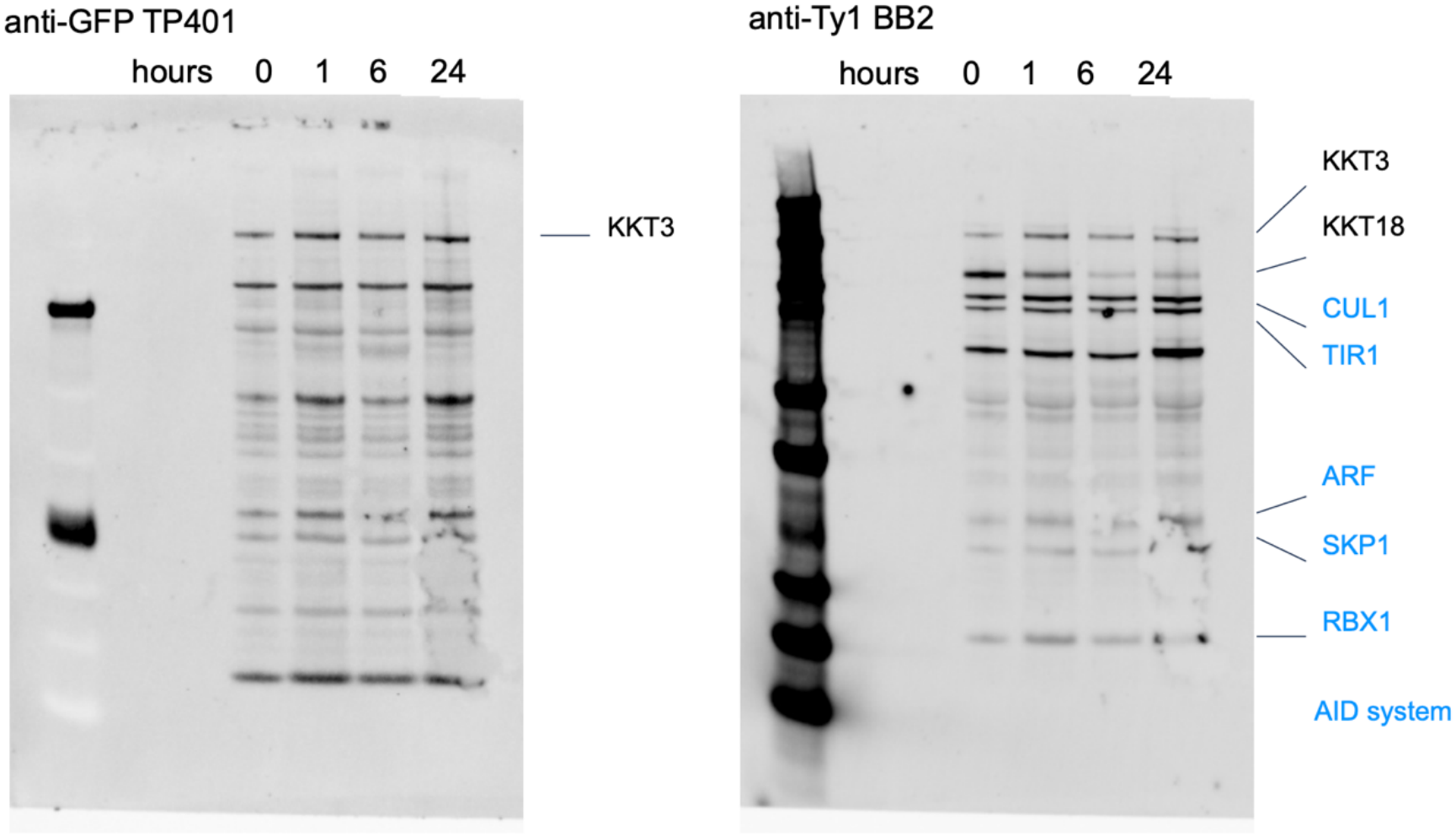
Uncropped immunoblots (figure supplement for Figure 9). Full, uncropped immunoblots corresponding to the cropped images in Figure 9B.

**Table 1.** Data collection and refinement statistics *.

| **Data collection** | *T. brucei* KKT17<sup>2–385</sup> |
|---|---|
| Beamline | Diamond Light Source I04 |
| Wavelength (Å) | 0.9795 |
| Space group | C 2 |
| Unit cell | 141.90Å 72.88Å 63.68Å<br>90° 110.59° 90° |
| Resolution range (Å) | 63.90-3.04 (3.09-3.04) |
| Unique reflections | 11772 (557) |
| Completeness (%) | 99.2 (98.9) |
| Multiplicity | 5.6 (5.7) |
| I/σI | 7.2 (0.7) |
| R<sub>merge</sub> | 0.162 (2.513) |
| R<sub>meas</sub> | 0.179 (2.761) |
| R<sub>pim</sub> | 0.075 (1.131) |
| CC<sub>1/2</sub> | 0.997 (0.342) |
| Wilson B-factor (Å<sup>2</sup>) | 96.35 |
| **Refinement** |  |
| Resolution range (Å) | 40.32–3.04 (3.34–3.04) |
| No. reflections | 11707 (2877) |
| R<sub>work</sub> | 0.277 (0.402) |
| R<sub>free</sub> | 0.296 (0.392) |
| Number of atoms | 2517 |
| Protein | 2517 |
| Solvent | 0 |
| RMS bonds (Å) | 0.0013 |
| RMS angles (°) | 0.42 |
| Ramachandran favoured (%) | 94.37 |
| Ramachandran allowed (%) | 4.83 |
| Ramachandran outliers (%) | 0.80 |
| Average B-factor (Å<sup>2</sup>) | 97.40 |

\* Statistics for the highest-resolution shell are shown in parentheses.

